# Functional genomics reveals metabolic vulnerabilities of DHODH-inhibited non-small cell lung cancer

**DOI:** 10.64898/2026.12.03.771058

**Authors:** Ahmad Alghadi, Pavel Jakoube, Julian Wong Soon, Petra Hyrossova, Ondrej Novotny, Isidora Mitric, Mirko Milosevic, Anna Shevzov-Zebrun, Radim Jarousek, Robert Stanko, Matthew G. Vander Heiden, Jakub Rohlena, Katerina Rohlenova

## Abstract

Inhibitors of dihydroorotate dehydrogenase (DHODH), an essential enzyme of de novo pyrimidine synthesis, have shown limited efficacy in solid tumors including non-small cell lung cancer (NSCLC), implying that cancer cells may activate compensatory metabolic programs. To define these, we performed metabolism-focused loss-of-function CRISPR screens in two NSCLC cell lines, using both genetic ablation and pharmacological inhibition of DHODH, at the uridine concentrations we measured in the interstitial fluid of NSCLC tumors. These screens identified synthetic-lethal metabolic vulnerabilities in nucleotide, folate, glycosylation and lipid metabolism, which we validated in three NSCLC cell lines. Most hits belonged to the N-glycosylation pathway. Folate cycle hits contained direct targets of pemetrexed, a first-line antifolate in advanced non-squamous NSCLC whose efficacy is frequently limited by resistance. DHODH loss sensitized all three NSCLC models to pemetrexed, with thymidylate synthase (TYMS), not DHFR or GART, being the primary target. Pemetrexed induced caspase-dependent intrinsic apoptosis that was not affected by environmental factors such as high uric acid or low glucose, known to reduce effectiveness of antifolates or DHODH inhibitors. Pemetrexed suppressed growth of orthotopic DHODH-knockout but not parental NSCLC tumors. Intermittent pharmacological DHODH inhibition was less effective than the genetic knockout, indicating that sustained target engagement is required. Together, these findings identify metabolic vulnerabilities of DHODH-deficient NSCLC and provide a functional-genomics resource of the metabolic weaknesses created by pyrimidine-synthesis blockade.

## Introduction

Pyrimidine nucleotides (UTP, CTP, and TTP) are critical for DNA replication, RNA transcription, DNA repair, and post-translational protein modifications, and are thus essential for proliferation and tumor growth. Pyrimidines can be produced de novo from glutamine, aspartate, phosphoribosyl pyrophosphate (PRPP), and bicarbonate in the de novo synthesis pathway (Fig. 1A) or salvaged, either internally or from the extracellular environment (1, 2). In non-proliferating somatic cells, the modest requirement for pyrimidines may be satisfied by salvage. In contrast, the high demand for pyrimidines in growing tumors dictates reliance on endogenous de novo synthesis (3). Hence, therapeutic targeting of de novo synthesis should provide better anti-cancer efficacy than salvage inhibitors.

**FIGURE 1:**
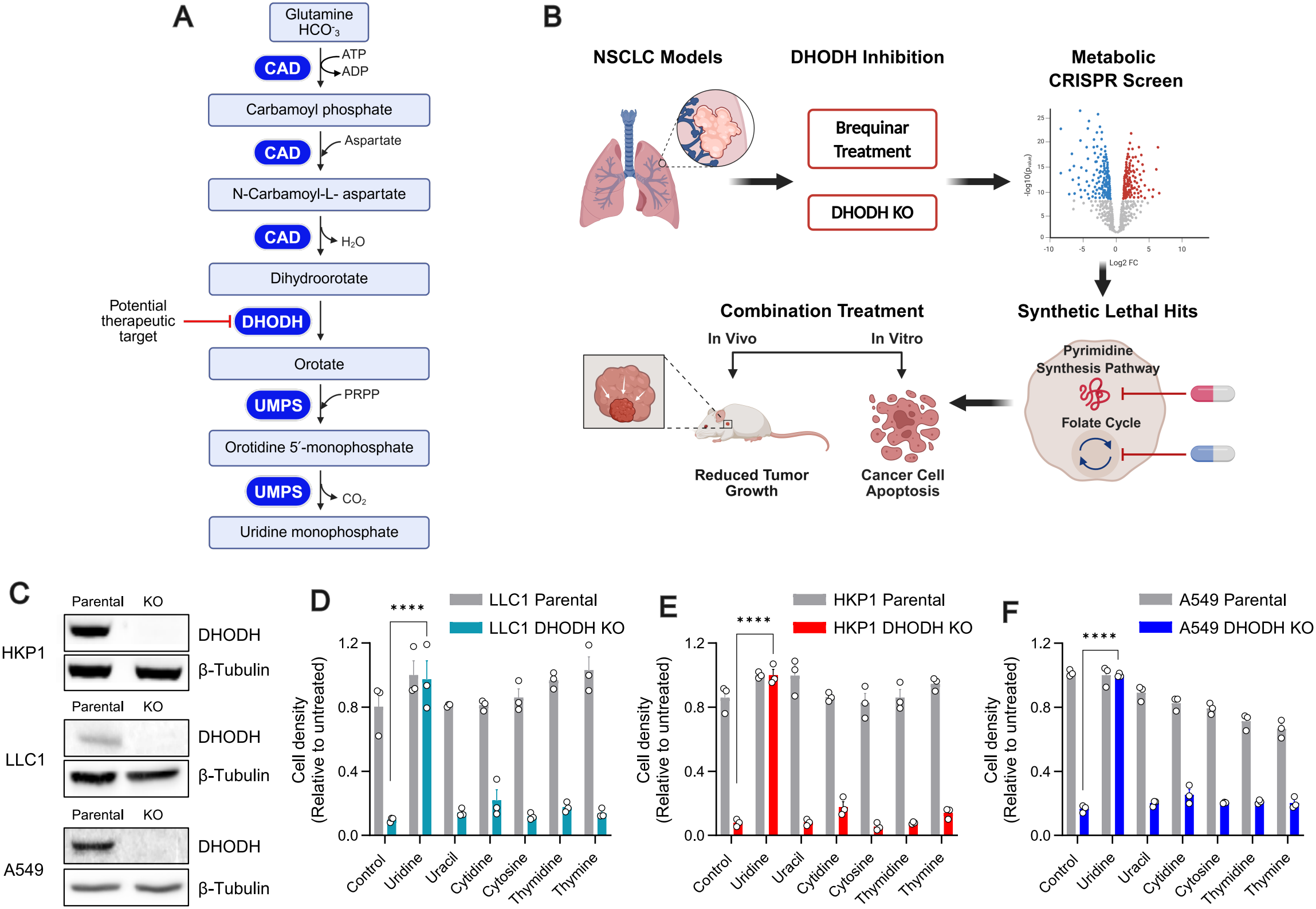
DHODH ablation disrupts de novo pyrimidine synthesis and induces uridine auxotrophy in nsclc cells. (A) Schematic representation of the de novo pyrimidine synthesis pathway. (B) Design of the study. (C) Immunoblot analysis confirming the loss of DHODH protein expression in CRISPR-mediated DHODH KO HKP1, LLC1, and A549 cells compared to their respective parental lines. β-Tubulin serves as a loading control. (D-F) Proliferation of parental and DHODH KO LLC1 (D), HKP1 (E), and A549 (F) cells. Cells were cultured under control conditions or supplemented with individual pyrimidine nucleosides or nucleobases (100 µM). Cell density was assessed by crystal violet staining. Data represent the mean ± SEM (n = 3); ****P < 0.0001, two way ANOVA.

Most inhibitors that target de novo synthesis, including those in clinical trials, are directed against dihydroorotate dehydrogenase (DHODH) (Fig. 1A) (1). This enzyme, localized at the outside face of the inner mitochondrial membrane, catalyzes conversion of dihydroorotate to orotate, the fourth step of the pathway, and interfaces with mitochondrial electron transport by donating electrons to coenzyme Q (4). However, DHODH inhibitors, including brequinar (BRQ), have shown limited clinical efficacy in solid tumors including in NSCLC, despite achieving effective plasma concentrations and on-target activity (1, 5). This suggests that cancer cells survive DHODH inhibition by relying on metabolic routes that become limiting only when de novo pyrimidine synthesis is blocked. Identifying these adaptations is essential for more efficient DHODH-directed anticancer therapy.

Lung cancer accounts for most cancer-related lethality world-wide (6). It comprises two main subtypes, small cell lung cancer (SCLC, ∼15% of cases) and non-small cell lung cancer (NSCLC, ∼85% of cases) (7). It has been demonstrated that SCLC is more sensitive to DHODH inhibition monotherapy than NSCLC (8). NSCLC thus represents a model in which it is possible to identify the metabolic mechanisms that enable cancer cell survival under DHODH blockade. A recent CRISPR-based screen in pancreatic cancer identified BCL-XL as a synthetic lethal partner of DHODH inhibition (9). Whether analogous vulnerabilities exist in NSCLC remains unknown.

To identify metabolic vulnerabilities that could be exploited in combination with DHODH loss, we performed a metabolism-focused loss-of-function CRISPR screen in DHODH-ablated NSCLC cells (Fig. 1B). Unlike in previous studies, the screen was conducted under uridine concentrations reflecting the tumor microenvironment of NSCLC. We show that thymidylate synthase (TYMS) and other folate cycle genes targeted by pemetrexed, a first-line therapy in advanced NSCLC whose benefit is frequently limited by resistance (10-12), are synthetic lethal with DHODH loss, establishing a rationale for combining DHODH inhibition with pemetrexed in NSCLC. Beyond the folate cycle, the screens defined a set of validated synthetic-lethal dependencies including protein N-glycosylation, establishing a functional-genomics map of the metabolic vulnerabilities of DHODH-inhibited NSCLC, with the folate cycle/TYMS as the most deeply characterized example.

## RESULTS

### DHODH loss disrupts de novo pyrimidine synthesis and induces uridine auxotrophy in NSCLC cells

To disable pyrimidine de novo synthesis in NSCLC cell lines, we generated DHODH knockout (KO) clones in murine (LLC1 and HKP1) and human (A549) NSCLC cells using CRISPR/Cas9-mediated gene editing. Western blot analysis confirmed the absence of DHODH protein in all KO cell lines (Fig. 1C). Consistent with an essential requirement for de novo pyrimidine synthesis in cancer cell growth (3, 13), loss of DHODH impaired proliferation across all three models (Fig. 1D-F). To confirm that the proliferative defect resulted from pyrimidine depletion and to test salvage substrate utilization by NSCLC cells, we supplemented the culture medium with individual pyrimidines. Uridine, the main salvage substrate (3, 14), fully restored proliferation in DHODH KO cells across all models. In contrast, no other pyrimidine nucleoside or nucleobase restored proliferation (Fig. 1D-F), indicating that NSCLC cell lines cannot take up or convert these nucleosides and nucleobases efficiently into pyrimidine nucleotides. Together, these data confirm that loss of DHODH blocks de novo pyrimidine synthesis and renders NSCLC cells dependent on extracellular uridine for proliferation.

### Uridine concentration present in NSCLC tumors sustains proliferation and respiration upon DHODH loss

Standard culture medium contains no uridine, the only substrate that supports proliferation of NSCLC cells with DHODH loss (see Fig. 1D-F). The requirement for DHODH is thus routinely assessed under conditions that do not reflect uridine availability in tumors. To establish culture at a tumor-relevant concentration of uridine, we performed quantitative LC-MS measurements in tumor interstitial fluid (TIF) of mouse NSCLC orthotopic tumors and in plasma from the same animals. Uridine was present at approximately 20 µM (range 5-48 µM) in TIF and 8 µM in plasma (Fig. 2A), consistent with previous reports from other tumor types (15-17). In addition to uridine, in TIF we detected uracil, cytidine, and deoxycytidine. Uracil was the most abundant pyrimidine metabolite in TIF, reaching approximately 100 µM (Fig. S1A). However, uracil, unlike uridine, cannot rescue proliferation of DHODH-deficient NSCLC cells (see Fig. 1D-F). Cytidine and deoxycytidine were present at substantially lower concentrations (Fig. S1B,C). To investigate whether the uridine concentration measured in TIF can support proliferation in the absence of DHODH, we tested the uridine dose dependence of DHODH KO NSCLC cell proliferation. Proliferation of parental cells was uridine-independent, but DHODH-deficient cells exhibited a dose-dependent increase in proliferation in response to uridine supplementation (Fig. 2B-D). At 20 µM uridine, the mean TIF concentration, LLC1 and HKP1 DHODH KO cells proliferated at approximately 50% of the rate observed under saturating uridine concentrations (204 µM), whereas A549 DHODH KO cells reached near-maximal proliferation at 20 µM uridine. These findings demonstrate that tumor-relevant uridine concentrations are sufficient to support growth of DHODH-deficient NSCLC cells.

**FIGURE 2.**
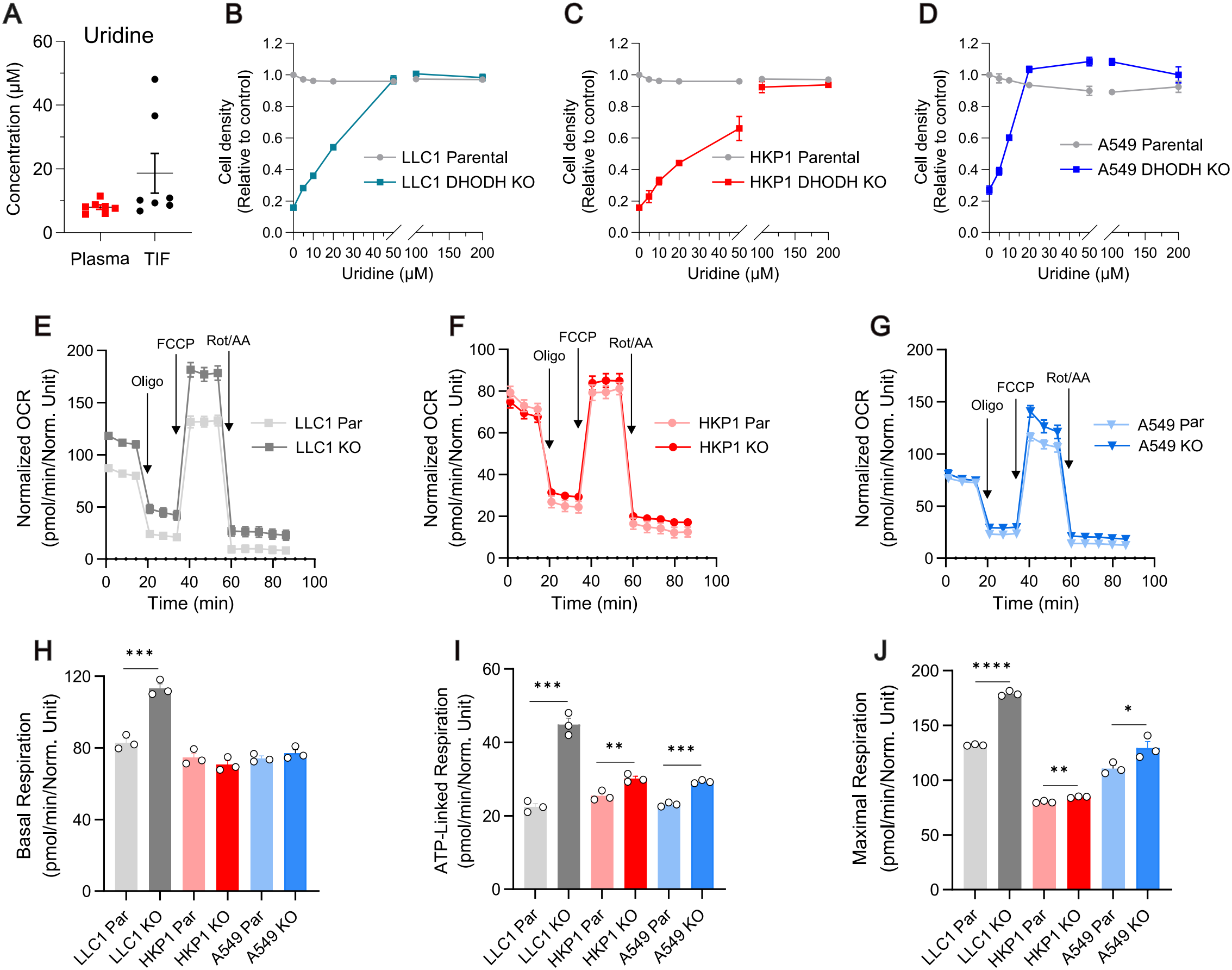
Chronic DHODH deficiency does not compromise bioenergetics in NSCLC cells. (A) Uridine concentrations measured in plasma and tumor interstitial fluid (TIF). (B-D) Proliferation of parental and DHODH KO LLC1 (B), HKP1 (C), and A549 (D) cells cultured for 72 h in increasing concentrations of uridine. Cell proliferation was assessed by crystal violet staining. Data were normalized to the control high-uridine condition (204 µM) within each genotype and are presented as mean ± SEM. (E-G) Real-time oxygen consumption rate (OCR) profiles of parental and DHODH KO LLC1 (E), HKP1 (F), and A549 (G) cells cultured in physiological uridine concentrations (20 µM) for 3 weeks prior to analysis using the Seahorse XF Cell Mito Stress Test. OCR was measured under basal conditions and following sequential injections of oligomycin (Oligo), FCCP, and rotenone/antimycin A (Rot/AA). (H-J) Quantification of basal respiration (H), ATP-linked respiration (I), and maximal respiration (J) derived from the OCR traces shown in E-G. All bioenergetic parameters were normalized to cell number. Data are presented as mean ± SEM (n = 3). Statistical significance was determined using an unpaired Student’s t-test. *P < 0.05, **P < 0.01, ***P < 0.001, ****P < 0.0001.

DHODH transfers electrons to coenzyme Q within the mitochondrial respiratory chain (1). Loss of DHODH could thus influence not only pyrimidine synthesis and proliferation, but also respiratory function, confounding data interpretation. Indirectly, DHODH deficiency could also impair bioenergetics by limiting pyrimidine availability for mitochondrial DNA maintenance and synthesis of mitochondrially encoded respiratory chain subunits. Previous studies have reported conflicting effects of DHODH inhibition on mitochondrial respiration, ranging from reduced to unchanged or even enhanced respiratory activity (18-20). To determine whether DHODH deficiency at physiological uridine levels alters cellular bioenergetics, NSCLC cells were maintained at the tumor-relevant 20 µM uridine concentration for three weeks to allow metabolic adaptation before analysis by a Seahorse extracellular flux analyzer. DHODH ablation increased mitochondrial respiration, measured as oxygen consumption rate (OCR), across all three NSCLC models (Fig. 2E-G). ATP-linked and maximal respiration were significantly elevated in LLC1, HKP1, and A549 DHODH KO cells, with the greatest effect in LLC1 cells, where basal respiration was also increased (Fig. 2H-J). These findings are consistent with a compensatory upregulation of mitochondrial function following DHODH loss, as previously proposed (18). The glycolytic activity, measured by the extracellular acidification rate (ECAR), was largely preserved (Fig. S1D-J). DHODH loss therefore does not drive a compensatory glycolytic shift under tumor uridine conditions, unlike in some previously reported models (19, 21). Together, these results demonstrate that uridine concentrations in NSCLC tumors sustain long-term proliferation of DHODH-deficient NSCLC cells without compromising bioenergetics. These conditions are thus suitable for long-term functional studies.

### Metabolism-focused CRISPR screening identifies glycosylation and folate metabolism genes as synthetic lethal with DHODH loss under physiological uridine availability

To systematically identify metabolic dependencies of NSCLC cells in the absence of de novo pyrimidine synthesis, we performed pooled loss-of-function CRISPR screens using an sgRNA library targeting ∼2,900 metabolic genes at physiological uridine concentrations (22). These experiments were performed in two NSCLC cell lines and with both genetic ablation and pharmacological inhibition of DHODH for a reliable readout. Parental and DHODH KO LLC1 and HKP1 cells, and corresponding parental cells treated with brequinar (BRQ; 5 µM), were cultured for 14 population doublings. The screens were performed at uridine concentration spanning the range measured in NSCLC TIF (see Fig. 2A). The TIF-mean concentration of 20 µM was used for LLC1 cells and 5 µM uridine concentration, corresponding to the lower range in TIF, was used for HKP1 cells. Dependencies shared in both screens are therefore expected to be robust across the concentration range of uridine that cancer cells are exposed to in the TME. sgRNA abundance was quantified by next-generation sequencing and analyzed using the MAGeCK pipeline (Fig. 3A) (23). Hits were called against the parental control, i.e., a gene was scored as selectively depleted only if it reached permutation FDR < 0.1 with a negative β in that condition and a negative Δβ relative to the parental control (see Methods; Tables S1-3 for complete results). Ranking of β scores across all targeted metabolic genes demonstrated that both DHODH KO cells and BRQ-treated parental cells acquired distinct metabolic dependencies compared to parental controls (Fig. 3B). As an internal control, the combined screen recovered the uridine salvage route on which DHODH-blocked cells must rely at physiological uridine, i.e., *Slc29a1*, the equilibrative nucleoside transporter (LLC1 DHODH KO), and the uridine kinase *Uck2* (LLC1 DHODH KO, HKP1 BRQ), which together constitute the two consecutive steps required to produce UMP from extracellular uridine. This is consistent with previous reports of physiological uridine salvage being a major route of resistance to DHODH inhibitors (24).

**FIGURE 3.**
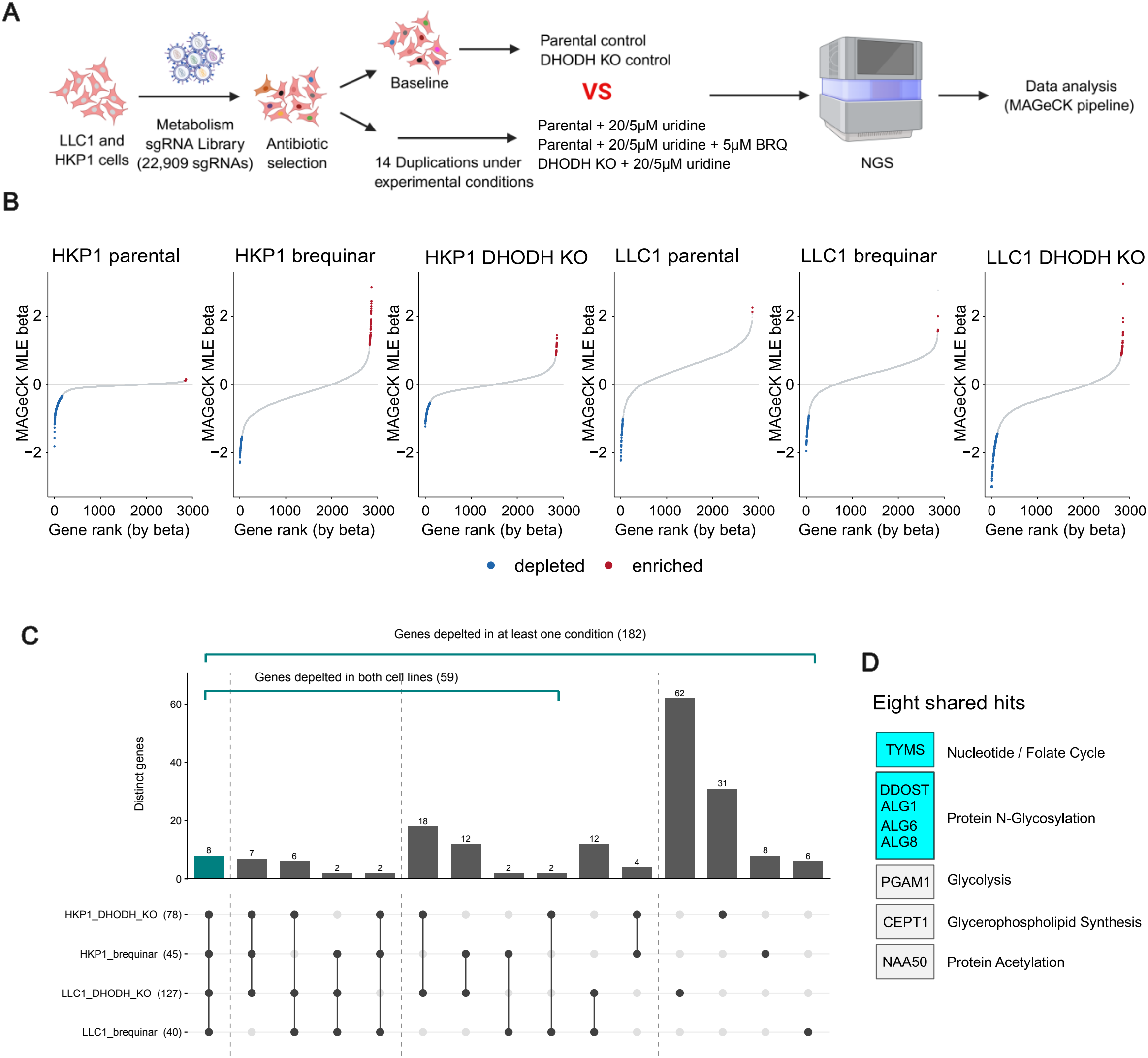
Metabolic CRISPR screen identifies pathways essential in NSCLC cells lacking DHODH function. (A) Schematic overview of the metabolism-focused loss-of-function CRISPR-Cas9 screening strategy performed in LLC1 and HKP1 cells. (B) Gene-level MAGeCK maximum-likelihood estimation (MLE) beta scores across the parental, brequinar (BRQ)-treated, and DHODH knockout (KO) conditions in HKP1 and LLC1 cells. Negatively selected genes are shown in blue and positively selected genes in red. (C) UpSet plot showing the overlap of significantly depleted genes across LLC1 DHODH KO, LLC1 BRQ, HKP1 DHODH KO, and HKP1 BRQ conditions. A total of 182 genes were depleted in at least one condition, 59 genes were depleted in at least one condition of both cell-line screens, and eight genes were shared across all four conditions. (D) Eight genes shared across all four conditions, grouped according to their associated metabolic pathways.

In total, 182 genes (Fig. 3C, Table S1) were depleted in at least one of the four conditions, and 59 genes were depleted in at least one condition of both screens. Eight of these (*Alg1, Alg6, Alg8, Ddost, Tyms, Cept1, Pgam1* and *Naa50*) were depleted in both conditions of both models (Fig. 3D, Table S1). These intersecting genes suggest that glycosylation (*Alg1, Alg6, Alg8, Ddost*), nucleotide metabolism/folate cycle (*Tyms*), glycerophospholipid synthesis (*Cept1*), glycolysis (*Pgam1*) and protein acetylation (*Naa50*) become required in NSCLC cells lacking DHODH activity.

The relevance of these eight shared hits is further strengthened by genes that were found depleted only in some of the experimental conditions. 14 of the 59 shared genes between the two cell lines are related to N-glycosylation and/or the hexosamine biosynthetic pathway (*Alg1, Alg2, Alg5, Alg6, Alg8, Alg9, Alg14, Ddost, Dolpp1, Dpm1, Ganab, Gmppb, Mgat1* and *Pgm3*). A second group (*Tyms, Dhfr, Dtymk, Tk1, Dctd, Uck2, Rrm1, Fpgs, Mtrr, Adsl*) maps onto nucleotide and folate metabolism. TYMS, a folate-dependent enzyme responsible for thymidylate synthesis downstream of both DHODH and uridine salvage, was negatively selected in all four conditions, while DHFR, a folate cycle enzyme, was a hit in both conditions of the LLC1 screen and in HKP1 DHODH KO cells. Both TYMS and DHFR are targets of pemetrexed, an antifolate used as a first-line therapy in advanced non-squamous NSCLC (25). In addition, *Paics*, coding for an enzyme located in the purine de novo synthesis between the folate-dependent steps catalyzed by GART and ATIC, pemetrexed targets, was depleted in LLC1 cells (both KO and BRQ). Incidentally, both *Gart* and *Atic* themselves were depleted in the LLC1 DHODH KO. Together this indicates that blocking de novo pyrimidine synthesis increases reliance on folate-dependent nucleotide metabolism.

Eight of the 59 hits depleted in both cell lines are within lipid metabolism (*Cept1, Pgs1, Kdsr, Oxsm, Hmgcs1, Mvd, Pmvk, Coasy*), a group well supported in the literature. Cept1, negatively selected across all four conditions, is the terminal enzyme in the Kennedy pathway, indicating that DHODH-deficient cells depend on phosphatidylethanolamine and phosphatidylcholine synthesis. This is consistent with an increased requirement for peroxisomal ether phospholipids in DHODH-deficient cells, needed for respirasome assembly and growth under nucleotide limitation (18) (see Fig. 2H-J, showing increased respiration in DHODH KO NSCLC cells). The mevalonate pathway hits, namely *Hmgcs1, Mvd* and *Pmvk*, mirror previously reported interactions between DHODH and the mevalonate pathway in other cancer types (26, 27).

With respect to glycolysis, the set of 59 genes contains *Pgam1, Pgk1* and *Ldha*, with *Pgam1* depleted in all 4 conditions. These are joined by *Aldoa, Tpi1, Eno1* and *Pkm* in LLC1 cells alone. All these hits map downstream of the glucose-6-phosphate and fructose-6-phosphate branch points that feed nucleotide sugar synthesis. This is consistent with a prior report of UDP-glucose synthesis competing for limited UTP in DHODH-inhibited cells, which reduces viability (28). Finally, *Naa50* was the only highly conserved hit (out of 8), which was not itself a metabolic enzyme. *Naa50* supports N-terminal acetylation of nascent polypeptides at the ribosome (29). As such, it could promote protein maturation prior to N-glycosylation in the endoplasmic reticulum, which comprises the largest number of screen hits.

The combined screens point to multiple metabolic pathways that become required in NSCLC cells when DHODH is blocked at uridine levels present in NSCLC tumors. We next focused on validating protein glycosylation, represented by the largest group of depleted genes, and the folate cycle, which contains depleted genes that are direct targets of pemetrexed, an antifolate clinically used in NSCLC.

### Protein N-glycosylation is a synthetic-lethal dependency of DHODH-deficient NSCLC cells

The most reproducible functional module identified across the screens was hexosamine biosynthesis pathway and protein N-glycosylation machinery. Multiple enzymes involved in these pathways (see above) were among the shared dependencies. For functional validation, we targeted two distinct steps within this metabolic network. Pharmacological inhibition of the hexosamine pathway enzyme PGM3 with FR054 preferentially reduced cell density in DHODH-deficient HKP1 cells relative to parental controls and more modestly also in LLC1, whereas A549 cells showed similar sensitivity irrespective of DHODH status (Fig. 4A–C). A549 is KRAS-mutated LKB1-null, unlike HKP1 or LLC1. As KRAS-mutated LKB1-null NSCLC cells are reportedly sensitive to hexosamine pathway inhibition already at baseline, this could mask the DHODH-linked effect (30).

**FIGURE 4.**
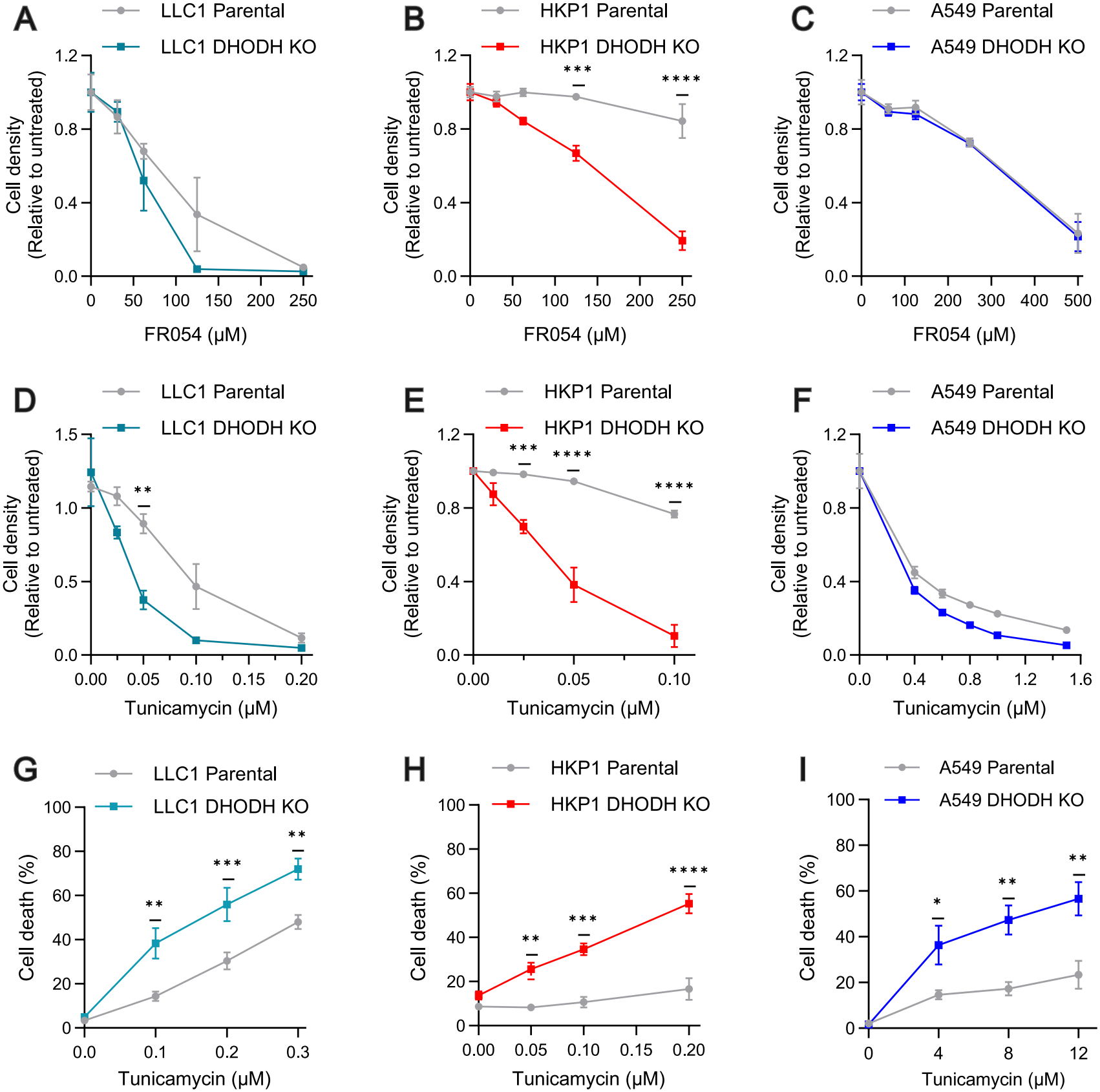
Protein N-glycosylation is a conserved synthetic-lethal dependency of DHODH-deficient NSCLC cells. (A–C) Relative cell density of parental and DHODH knockout (KO) LLC1 (A), HKP1 (B), and A549 (C) cells cultured at 204 μM uridine, treated with increasing concentrations of the PGM3 inhibitor FR054. (D–F) Relative cell density of parental and DHODH KO LLC1 (D), HKP1 (E), and A549 (F) cells cultured at 204 μM uridine, treated with the indicated concentrations of tunicamycin. (G–I) Percentage of dead cells in parental and DHODH KO LLC1 (G), HKP1 (H), and A549 (I) cells cultured in medium supplemented with 20 µM uridine and treated with the indicated concentrations of tunicamycin. Data represent the mean ± SEM (n = 3); *P < 0.05, **P < 0.01, ***P < 0.001, ****P < 0.0001, two way ANOVA.

Inhibition of PGM3 by FR054 is expected to reduce intracellular UDP-GlcNAc, a general glycosylation substrate, and thus affect both N- and O-linked glycosylation. To address the dependency on N-glycosylation specifically, we treated cells with tunicamycin, a selective inhibitor of N-glycosylation. Tunicamycin reduced cell density in DHODH-deficient LLC1 and HKP1 cells and increased cell death in DHODH-deficient cells across all three cell lines (Fig. 4D–I). Hence, in line with the screen data, DHODH-ablated cells are sensitized to the loss of N-glycosylation.

Unlike the N-glycosylation genes, the genes linked to glycosaminoglycan and O-glycan biosynthesis such as OGT, the O-GlcNAc transferase, and OGA (O-GlcNACase) are not present in the metabolic sgRNA library. To test whether the DHODH-ablated cancer cells are also sensitized to O-glycan biosynthesis, we used ST045849 (TT04), an OGT inhibitor. ST045849 decreased cell density only in DHODH-deficient LLC1 cells, but not in the corresponding HKP1 or A549 cells (Fig. S2A–C), indicating that disruption of DHODH does not universally sensitize cancer cells to the inhibition of O-GlcNAcylation. This result underscores that the N-glycosylation pathway, rather than a generalized requirement for glycan metabolism, becomes selectively essential in the absence of de novo pyrimidine synthesis in NSCLC cells.

Beyond protein N-glycosylation and the folate cycle (covered below), the screens nominated additional metabolic modules. Out of these, we functionally validated the mevalonate/lipid linked hits, because mevalonate pathway inhibitors statins are widely used clinically for other indications. Lovastatin selectively reduced the viability of DHODH-deficient HKP1 cells (Fig. S3A), consistent with the negative selection of the mevalonate-pathway enzyme PMVK in the DHODH KO condition of both screens and with reported interactions between DHODH and the mevalonate pathway in other cancer types (26, 27).

### DHODH deficiency sensitizes NSCLC cells to pemetrexed

Because the folate/one-carbon pathways were the strongest dependency with a direct translational relevance in NSCLC through the antifolate pemetrexed, we focused on them in detail. Pemetrexed which is clinically approved as a first-line therapy in advanced NSCLC inhibits TYMS, DHFR, and the folate-dependent purine synthesis enzymes GART and ATIC (Fig. 5A) (25). Furthermore, DepMap co-dependence analysis indicates that the folate cycle gene hits from our screens are functionally more closely coupled to DHODH across all cancer cell lines than the N-glycosylation genes (Fig. S4A).

**FIGURE 5.**
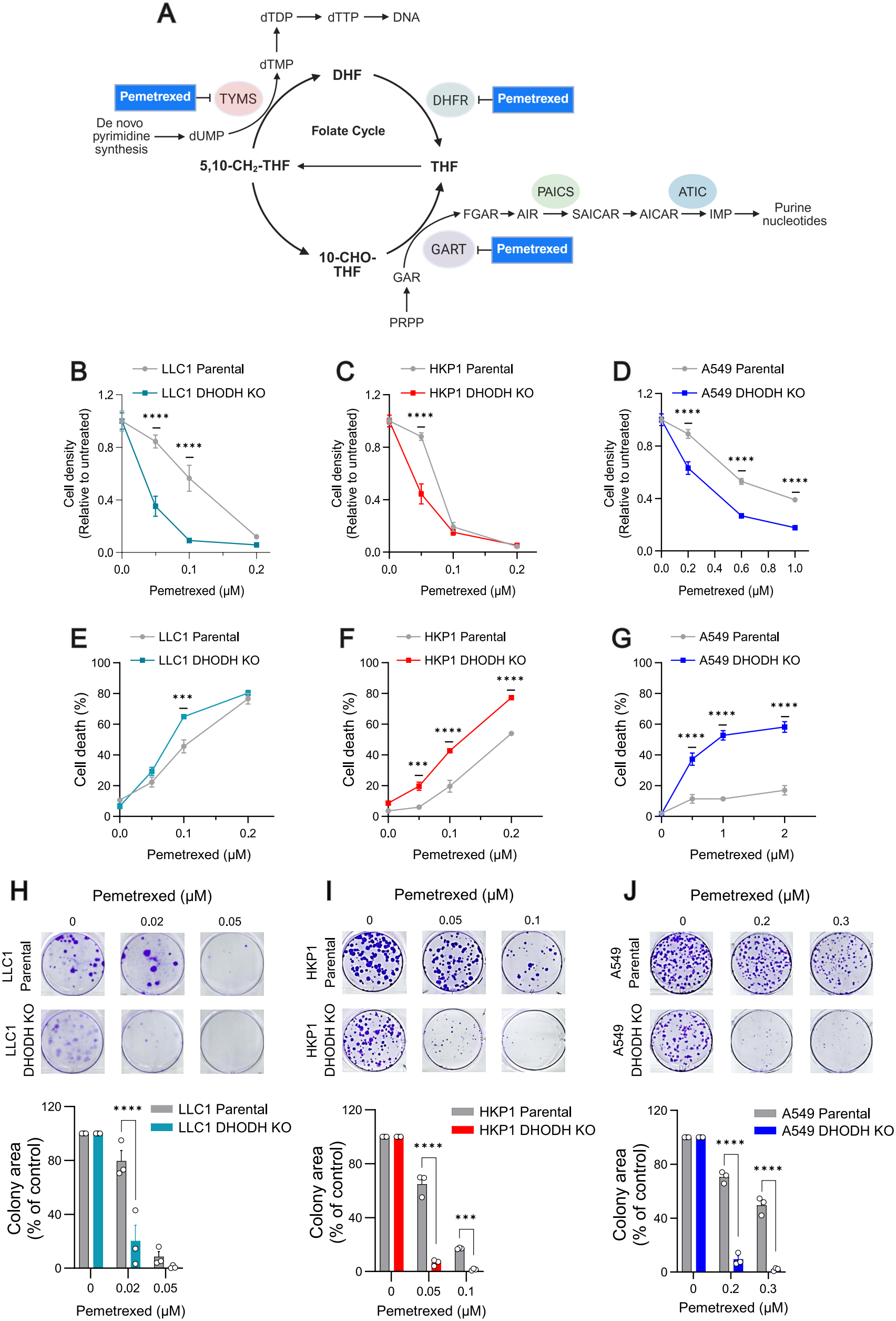
DHODH deficiency sensitizes NSCLC cells to pemetrexed cytotoxicity in vitro. (A) Schematic illustrating the molecular targets of pemetrexed within the folate cycle and their links to nucleotide metabolism. (B-D) Proliferation of LLC1 (B), HKP1 (C), and A549 (D) parental and DHODH KO cells cultured at 204 μM uridine, treated with the indicated concentrations of pemetrexed, assessed by crystal violet staining. (E-G) Cell death in LLC1 (E), HKP1 (F), and A549 (G) parental and DHODH KO cells cultured at 20 μM uridine and treated with the indicated concentrations of pemetrexed, analyzed by flow cytometry. (H-J) Representative images (top) and corresponding quantification (bottom) of clonogenic survival assays for LLC1 (H), HKP1 (I), and A549 (J) parental and DHODH KO cells exposed to the indicated concentrations of pemetrexed at 20 μM uridine concentration. Colony area is expressed as a percentage of the untreated control for each respective genotype. Data represent the mean ± SEM (n = 3); *P < 0.05, ***P < 0.001, ****P < 0.0001, two way ANOVA.

To determine whether DHODH loss sensitizes cancer cells to pemetrexed, we assessed their proliferation in medium supplemented with 204 µM uridine (14, 18), a concentration where basal proliferation rates of parental and DHODH KO cells are equal (see Fig. 1D-F). DHODH-deficient cells exhibited markedly increased sensitivity to pemetrexed compared with parental controls across all three models (Fig. 5B-D), demonstrating that pemetrexed sensitivity conferred by DHODH loss cannot be rescued by uridine salvage. To directly assess drug-induced cytotoxicity, we measured cell death in medium supplemented with 20 µM uridine. Pemetrexed induced cell death more potently in DHODH KO cells relative to parental controls across all three models (Fig. 5E-G). Finally, we assessed long-term proliferative capacity using a clonogenic survival assay. Compared to parental cells, pemetrexed suppressed much more strongly colony formation from DHODH-deficient cells cultured in the presence of 20 µM uridine (Fig. 5H-J). Importantly, this effect persisted under supraphysiological uridine supplementation (204 µM; Fig. S4B-D), confirming that extracellular uridine cannot overcome the synthetic lethal interaction. Together, these data demonstrate that DHODH deficiency enhances sensitivity to pemetrexed across multiple NSCLC models.

To determine whether pharmacological DHODH inhibition recapitulates the effects of genetic DHODH loss, we combined the DHODH inhibitor brequinar with pemetrexed. In A549 clonogenic assays, acute co-treatment with brequinar and pemetrexed did not significantly reduce colony formation compared with pemetrexed alone. However, 3 weeks of brequinar pretreatment markedly enhanced the reduction in clonogenic survival (Fig. 6A,B) and increase in cell death (Fig. 6C) induced by pemetrexed. Consistently, in HKP1 and LLC1 cells prolonged brequinar pretreatment followed by pemetrexed reduced clonogenic survival compared with the corresponding acute treatment condition (Fig S4E-G). In LLC1 cells, which detach very easily, prolonged brequinar pretreatment alone already substantially reduced colony numbers, and the addition of pemetrexed had no additional effect.

**FIGURE 6.**
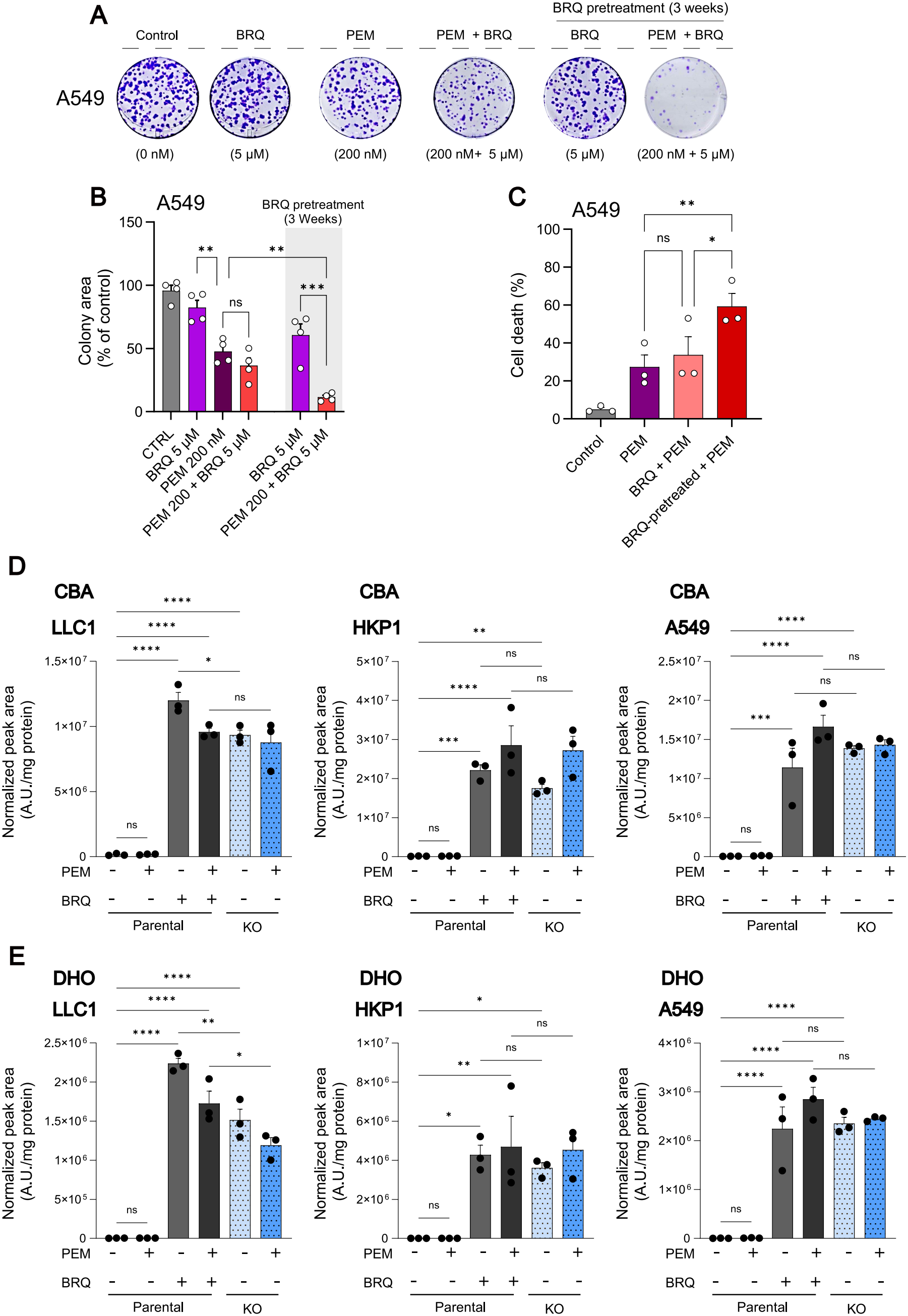
Combined DHODH and antifolate inhibition alters cell survival and nucleotide metabolism in NSCLC cells. (A, B) Clonogenic survival of A549 cells cultured in medium supplemented with 20 µM uridine and treated with BRQ, PEM, or their combination, as indicated. For the BRQ-pretreated conditions, cells were cultured with BRQ for 3 weeks before seeding for the clonogenic assay, and BRQ was maintained during subsequent PEM treatment. Representative colony images are shown in (A), and colony area was quantified in (B). Colony area is expressed as a percentage of the untreated control. Statistical significance was determined by one-way ANOVA. (C) Cell death in A549 cells cultured in medium supplemented with 20 µM uridine following treatment with PEM, BRQ + PEM, or PEM after 3 weeks of BRQ pretreatment, as indicated. Statistical significance was determined by one-way ANOVA. (D, E) Targeted LC–MS analysis of parental and DHODH KO LLC1, HKP1, and A549 cells treated with PEM, BRQ, or their combination. Normalized peak areas of carbamoyl aspartate (CBA) (D) and dihydroorotate (DHO) (E) are shown. Peak areas were normalized to total protein content. Statistical significance was determined by one-way ANOVA. Data are presented as mean ± SEM from n = 3 independent biological replicates. ns, not significant; *P < 0.05, **P < 0.01, ***P < 0.001, ****P < 0.0001.

Together, these results indicate that prolonged DHODH inhibition can enhance pemetrexed sensitivity.

### Metabolic response to pemetrexed and brequinar treatment confirms target engagement

To assess whether reduced effectiveness of pharmacological combination might be explained by incomplete enzyme inhibition (when compared to the genetic KO), we performed targeted LC-MS metabolomic profiling of DHODH KO and parental A549, HKP1, and LLC1 cells treated with pemetrexed, brequinar, or their combination. Both DHODH KO and brequinar treatment resulted in similar accumulation of the upstream pyrimidine synthesis intermediates carbamoyl aspartate (CBA) and dihydroorotate (DHO) (Fig. 6D,E), accompanied by depletion of UMP, UDP, and UTP across all three cell lines, indicating effective inhibition of DHODH (Fig. S5A-C). In contrast, consistent with inhibition of TYMS, pemetrexed treatment caused marked accumulation of dUMP (Fig. S5D). Combined treatment produced a composite metabolic profile characterized by accumulation of CBA, DHO and reduced accumulation of dUMP, together with depletion of UMP, UDP, UTP. This indicates simultaneous disruption of de novo pyrimidine synthesis and folate-dependent nucleotide metabolism. Because DHODH KO and brequinar-inhibited cells have a similar metabolic profile (Fig. 6D,E, S5B-E, Table S4), we conclude that the lower effectiveness of pharmacological combination compared to the genetic KO cannot be explained by incomplete target engagement.

### TYMS inhibition is the primary driver of antifolate sensitivity in DHODH-deficient NSCLC cells

The metabolomics results above indicate that TYMS is inhibited in our pemetrexed-treated models. To determine which of the targets of pemetrexed (TYMS, DHFR or GART) is the primary driver of the enhanced sensitivity of DHODH-suppressed NSCLC cells to this drug, we inhibited each enzyme individually using selective inhibitors. TYMS directly catalyzes the conversion of dUMP to dTMP, a critical step in DNA synthesis (Fig. 7A) (31). Inhibition of TYMS with raltitrexed reduced proliferation and markedly increased cell death in DHODH KO cells compared with parental controls in all three NSCLC models (Fig. 7B-G). There was a synergy between DHODH loss and pemetrexed or raltitrexed regarding suppression of proliferation and induction of cell death, as determined by the Bliss analysis (Fig. S6A). Consistent with these findings, DHODH-deficient cells exhibited a marked reduction in clonogenic survival following raltitrexed treatment, whereas parental cells remained comparatively resistant (Fig. 7H-J). These results demonstrate that loss of DHODH creates a pronounced vulnerability to TYMS inhibition. To determine whether this increased sensitivity was associated with reduced TYMS expression as previously suggested (32), we examined TYMS protein levels by immunoblotting and found no differences between parental and DHODH KO cells in any of the three models (Fig. 7K). This indicates that the enhanced response to raltitrexed is not driven by reduced TYMS abundance. In contrast to TYMS inhibition, inhibition of DHFR with pralatrexate produced modest, although significant, effects on proliferation and cell viability (Fig. S6B-G). Inhibition of GART with lometrexol reduced proliferation of DHODH KO cells more than parental cells only in LLC1 and A549 (Fig. S6H-J) and induced cell death selectively in DHODH KO A549 cells (Fig. S6K-M). In HKP1 cells lometrexol produced no genotype-selective effect, suppressing proliferation of parental and DHODH KO to a similar extent (Fig. S6I). Further, lometrexol induced no cell death in LLC1 or HKP1 at the concentrations tested (Fig. S6K, L). Overall both inhibitors produced smaller effects than raltitrexed. Together, these findings suggest that TYMS is the primary driver of pemetrexed toxicity in DHODH-deficient NSCLC cells, and that the other pemetrexed targets in folate metabolism may contribute indirectly by compromising availability of folate substrates that are essential for TYMS activity.

**FIGURE 7.**
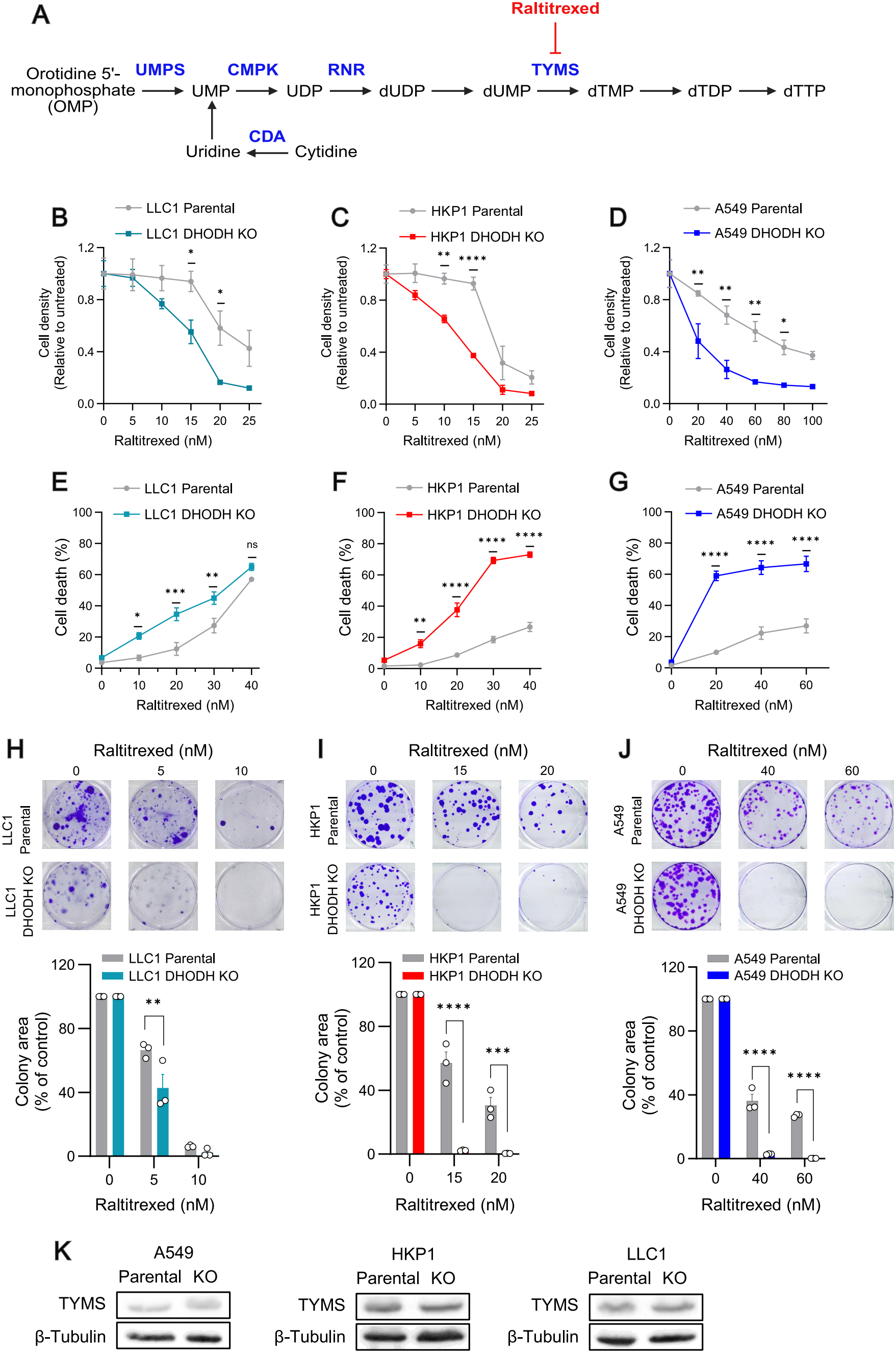
DHODH deficiency selectively sensitizes NSCLC cells to TYMS-specific inhibition by raltitrexed. (A) Schematic depicting TYMS as the target of raltitrexed in pyrimidine synthesis. (B-D) Relative cell density of parental and DHODH KO LLC1 (B), HKP1 (C), and A549 (D) cells cultured in medium supplemented with 204 µM uridine and treated with the indicated concentrations of raltitrexed, as assessed by crystal violet staining. (E-G) Quantification of cell death in parental and DHODH KO LLC1 (E), HKP1 (F), and A549 (G) cells cultured in medium supplemented with 20 µM uridine and treated with increasing doses of raltitrexed, determined by flow cytometry. (H-J) Representative images (top) and corresponding quantification (bottom) of clonogenic survival assays for parental and DHODH KO LLC1 (H), HKP1 (I), and A549 (J) cells cultured in medium supplemented with 20 µM uridine and exposed to the indicated concentrations of raltitrexed. Colony area is expressed as a percentage of the untreated control. Data represent the mean ± SEM (n = 3); *P < 0.05, **P < 0.01, ***P < 0.001, ****P < 0.0001, two-way ANOVA. (K) TYMS protein expression in parental and DHODH KO A549, HKP1, and LLC1 cells. β-Tubulin was used as a loading control. Representative image of n = 2 independent replicates.

### Pemetrexed-induced cell death in DHODH-deficient cells is mediated by caspase-dependent apoptosis

DHODH inhibition has been linked to apoptotic cell death, but sensitization to ferroptosis has also been reported (28, 33). To determine the mode of cell death induced by pemetrexed in DHODH-deficient cells, we used the pan-caspase inhibitor Z-VAD-FMK. Exposure to Z-VAD-FMK was completely lethal to cultured LLC1 cells irrespective of the DHODH status (data not shown), consistent with prior reports of Z-VAD-FMK toxicity in murine cell lines via autocrine TNFα-mediated necroptosis (34). LLC1 cells were therefore excluded from these experiments. In HKP1 and A549 DHODH KO cells, Z-VAD-FMK attenuated pemetrexed-induced cell death in a dose-dependent manner (Fig. 8A,B), indicating that caspase activation contributes to pemetrexed-induced cell death upon DHODH loss. Consistent with activation of the intrinsic pathway of apoptosis (35), western blot analysis revealed cleavage of Caspase-9, Caspase-3, Caspase-7, and PARP following pemetrexed treatment in DHODH-deficient cells (Fig. 8C). Full-length Caspase-8 levels were unchanged, providing no evidence for engagement of the extrinsic pathway. Co-treatment with Z-VAD-FMK reduced cleavage of Caspase-9, Caspase-3, Caspase-7, and PARP, confirming a caspase-dependent mechanism. Together, these data show that pemetrexed kills DHODH-deficient NSCLC cells through caspase-dependent apoptosis.

**FIGURE 8.**
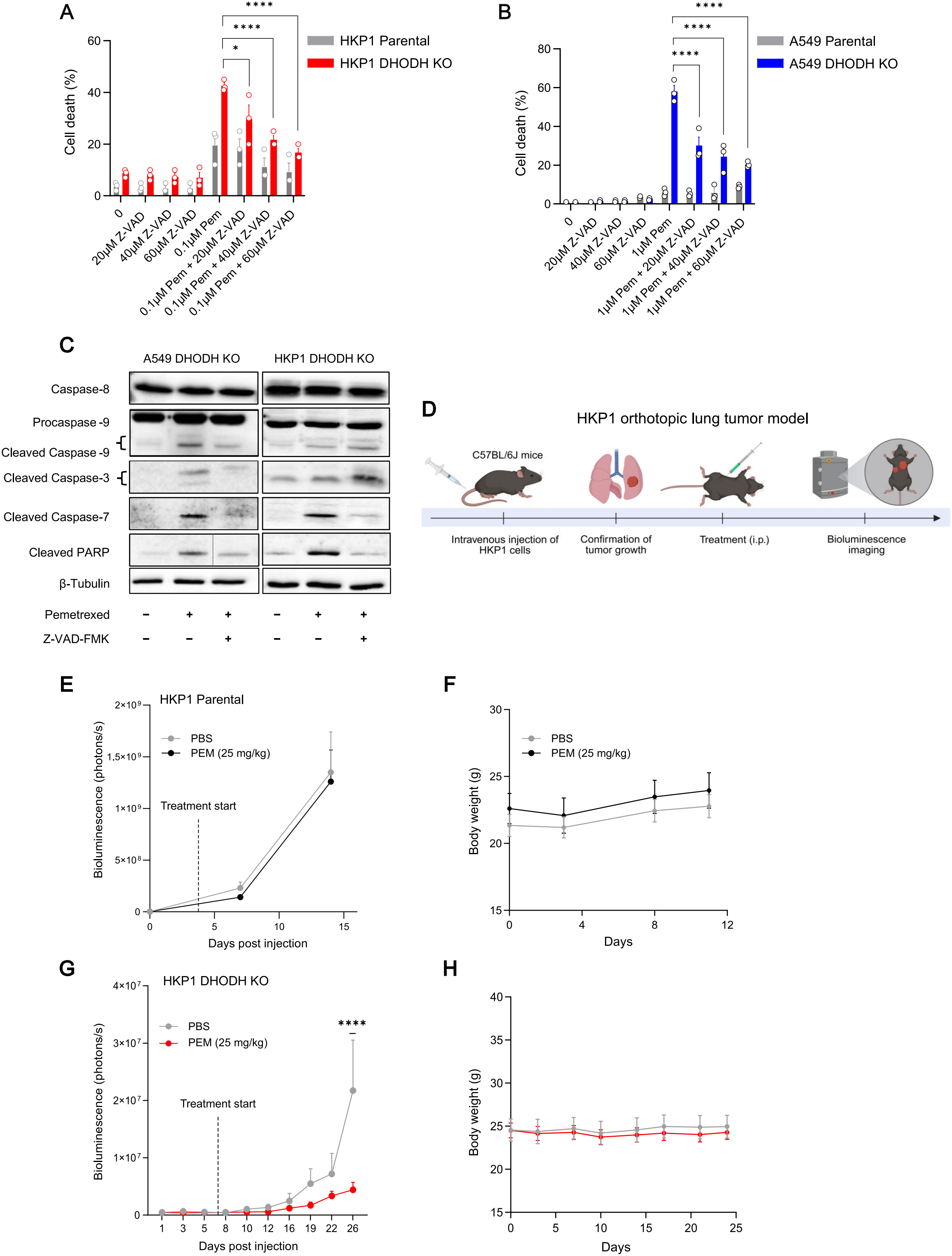
Pemetrexed induces caspase-dependent intrinsic apoptosis in DHODH-deficient nsclc cells and selectively suppresses dhodh-deficient hkp1 tumors in vivo. (A, B) Cell death in parental and DHODH KO HKP1 (A) and A549 (B) cells treated with pemetrexed (PEM) in the presence of increasing concentrations of the pan-caspase inhibitor Z-VAD-FMK, as indicated. Cell death was quantified by flow cytometry. Cells were cultured in medium supplemented with 20 µM uridine. Data are presented as mean ± SEM (n= 3). Statistical significance was determined by two-way ANOVA followed by multiple-comparison testing; *P < 0.05, ****P < 0.0001. (C) Immunoblot analysis of apoptotic markers in A549 and HKP1 DHODH KO cells treated with PEM (1 µM for A549 and 0.1 µM for HKP1) in the presence or absence of Z-VAD-FMK (40 µM). Cells were cultured in medium supplemented with 20 µM uridine. The vertical dashed line indicates spliced out lanes. Data are representative of n = 2 independent experiments. (D) Schematic representation of the orthotopic HKP1 lung tumor model. C57BL/6J mice were inoculated intravenously (i.v.) with luciferase-expressing HKP1 cells. Following confirmation of lung tumor establishment, mice were treated with PEM (25 mg/kg) or PBS (vehicle control), and tumor growth was monitored by bioluminescence imaging. (E, F) Tumor growth (E) and body weight (F) in mice bearing HKP1 parental tumors treated with PBS or PEM (25 mg/kg). Tumor burden was assessed by bioluminescence imaging and quantified as total photon flux (photons/s). The dashed vertical line in (E) indicates the start of treatment. Data are presented as mean ± SEM (n ≥ 5 mice per group). (G, H) Tumor growth (G) and body weight (H) in mice bearing HKP1 DHODH KO tumors treated with PBS or PEM (25 mg/kg). Tumor burden was assessed by bioluminescence imaging and quantified as total photon flux (photons/s). The dashed vertical line in (G) indicates the start of treatment, which was initiated later than in mice bearing parental tumors. Statistical significance was determined by two-way ANOVA. Data are presented as mean ± SEM (n = 6 mice per group). ****P < 0.0001 versus the PBS-treated group.

### DHODH-loss-induced sensitization to antifolates is maintained in tumor-relevant culture conditions

Sensitivity to inhibitors of nucleotide metabolism is, apart from uridine availability, influenced by the extracellular nutrient composition. For example, it was reported that low glucose conditions interfere with induction of apoptosis by DHODH inhibitors and that uric acid reduces the effectiveness of antifolate treatment (28, 36). To establish whether low glucose and uric acid affect DHODH-loss-induced sensitization to antifolates under tumor-like metabolic conditions, we first measured glucose and uric acid concentrations in mouse plasma and in the tumor interstitial fluid from mouse NSCLC tumors. Glucose levels were lower, while uric acid levels were higher in TIF compared with plasma or with standard culture media (Fig. S7A,B). We therefore evaluated antifolate sensitivity in Human Plasma-Like Medium (HPLM), which more closely resembles the metabolite concentrations of NSCLC TIF than conventional culture media (Fig. S7C). Because standard HPLM contains only 3 µM uridine, the medium was supplemented to the tumor-relevant concentration of 20 µM. Despite the previously reported desensitization by low glucose and uric acid (28, 36), DHODH-deficient A549 cells remained sensitized to both pemetrexed and the selective TYMS inhibitor raltitrexed (Fig. S7D,E).

To specifically address the impact of low glucose conditions (28), we treated A549 parental and DHODH KO cells with pemetrexed under different glucose concentrations. Irrespective of glucose availability, DHODH KO cells remained significantly more sensitive to pemetrexed than parental cells (Fig. S7F). Glucose limitation therefore does not eliminate the enhanced pemetrexed sensitivity conferred by DHODH loss. Next we tested the role of uric acid. Supplementing DMEM with uric acid to a final concentration of 350 µM did not significantly alter the cytotoxic effects of either pemetrexed or raltitrexed in parental or DHODH KO A549 cells (Fig. S7G-J).

Collectively, these results indicate that DHODH-loss-induced sensitization to pemetrexed and raltitrexed in NSCLC cells is maintained at tumor-like concentrations of glucose and uric acid, the nutrients previously reported to limit the cytotoxicity of antifolates and DHODH inhibitors.

### Sustained DHODH disruption sensitizes NSCLC tumors to pemetrexed in vivo

To determine whether DHODH disruption sensitizes NSCLC to antifolates in vivo, we selected A549 human lung adenocarcinoma-derived tumors in immunodeficient NSG mice. A549 cells, the NSCLC model with the strongest sensitization by pemetrexed at tumor-relevant uridine concentration in vitro (see Fig. 5E-G), were applied subcutaneously into NSG mice. When palpable tumors appeared, the animals were treated with pemetrexed, brequinar and the pemetrexed+brequinar combination. While the additional advantage of the combination when compared to brequinar alone was not substantial, tumors responded significantly better to pemetrexed+brequinar than to pemetrexed alone (Fig. S8C) and animals did not lose weight throughout the experiment (Fig. S8D). This documents that brequinar co-treatment improves response to pemetrexed in the human A549 model in vivo.

As A549 cells require immunodeficient hosts, we next switched to an orthotopic syngeneic mouse NSCLC model based on luciferase-expressing HKP1 cells. Animals were treated as above and tumors were followed by bioluminescence. Compared to the subcutaneous model, the treatment in this more aggressive model was less effective overall. The pemetrexed+brequinar combination trended towards a better response than single treatments alone, although this was not statistically significant (Fig. S8A). The animal weight was not affected (Fig. S8B). Several factors could account for this result, including lack of sustained target engagement, an adverse impact on the immune system, and the high plasma thymidine concentration reported in mice (37), which could be more pronounced in well-vascularized lungs than in poorly vascularized subcutaneous tumors. As sustained inhibition of DHODH was required for efficient sensitization to pemetrexed in vitro (see Fig. 6A-C), we established lung orthotopic tumors from parental and DHODH KO HKP1 NSCLC cells and treated them with pemetrexed or vehicle (PBS). Tumors from DHODH KO cells grew more slowly than those from parental cells, as expected. Treatment was therefore initiated separately for parental and KO tumors, ensuring that both genotypes were treated at comparable tumor burden. Here, consistent with in vitro results, pemetrexed markedly suppressed tumor progression in mice bearing DHODH-deficient, but not parental tumors, without detectable weight loss (Fig. 8D-H). These findings suggest that sustained DHODH disruption is required also for sensitization to antifolate treatment in vivo.

## Discussion

The prevalence and severity of NSCLC, and the frequent resistance to its current therapies, call for improved therapeutic approaches. The key finding of this study is that disruption of de novo pyrimidine synthesis at DHODH sensitizes NSCLC to pemetrexed treatment, the current first-line therapy in advanced disease, and that N-glycosylation is a synthetic lethality with DHODH loss in NSCLC cells. Both liabilities emerged from a metabolism-focused CRISPR screen and follow-up experiments performed at the uridine concentration that NSCLC cells encounter in the tumor microenvironment, conditions where tumor-level uridine salvage can occur. Although uridine salvage is a major mechanism of resistance to DHODH inhibition (24), neither of the two combinations is compromised by it.

Loss of N-glycosylation genes was the most frequent dependency in the screens, and the composition of the hit list points to substrate supply as the underlying cause. N-glycan assembly consumes UDP-sugars, and synthesis of the UDP-sugars competes for the UTP pool that DHODH loss restricts (28). N-glycosylation in DHODH-deficient cells may therefore operate close to a threshold at which any further reduction is no longer tolerated. Consistently, gene products such as *Pgm3* in the hexosamine synthesis pathway that provides UDP-sugars as well as those that consume them for N-glycosylation (such as the Alg5 and Alg6-containing pathway) were selectively depleted in DHODH-deficient NSCLC cells. Tunicamycin, which blocks the first committed step of the N-glycosylation pathway, was selectively toxic to DHODH-deficient cells in all three NSCLC models, and its target Dpagt1 was itself depleted in both LLC1 screens. In contrast, machinery required for O-glycosylation (including genes such as *C1galt1, Pomt1* and *Pomt2*) was not essential, despite using the same UDP-sugar substrates. Unlike O-glycosylation, N-glycosylation is required for proper protein folding in the endoplasmic reticulum. Failure to glycosylate nascent proteins is a canonical trigger of endoplasmic reticulum stress. Whether the resulting death reflects an unfolded protein response remains to be established. Our metabolism-focused library contained neither the UPR sensors nor the ERAD machinery, so the screens could not address this question directly. Potential translation of this liability will require new agents, since no inhibitor of N-glycosylation is in clinical use.

In contrast to N-glycosylation inhibitors, the antifolate pemetrexed is used clinically in advanced non-squamous NSCLC. All four pemetrexed targets were detected as hits in our screens. TYMS in every screen condition, DHFR in three out of four, and GART and ATIC in the LLC1 knockout condition alone. All four are folate-dependent, with TYMS and DHFR acting within the folate cycle and GART and ATIC consuming 10-formyl-tetrahydrofolate in purine synthesis. TYMS was the most consistent hit, and the primary cause of synergy between pemetrexed treatment and DHODH-loss. The other enzymes seem to play a secondary role. Most likely, their loss may restrict availability of folate cycle-produced 5,10-methylene-tetrahydrofolate, a one carbon donor for TYMS. In support, in our NSCLC models inhibition of GART induced least cell death, inhibition of DHFR induced an intermediate level of cell death and inhibition of TYMS induced the greatest level of cell death. Consistently, thymidylate kinase, which replenishes thymidine deoxynucleotides downstream of TYMS, was also found as a cell line-agnostic hit synthetic lethal with DHODH deficiency in our CRISPR screen. We thus conclude that in DHODH-ablated NSCLC cells, TYMS is the primary synthetic lethal target of pemetrexed. Notably, TYMS upregulation is the most frequently reported mechanism of clinical pemetrexed resistance, which reinforces the rationale for lowering the TYMS threshold through DHODH blockade (10-12).

Apoptosis is the dominant form of cell death induced by combining pemetrexed with DHODH loss. This is consistent with TYMS as the primary synthetic lethal target of pemetrexed, because thymidylate depletion drives replication stress and DNA damage, which engage intrinsic apoptosis (31, 38). The central role of apoptosis in DHODH-loss induced cell death is supported by a prior report from pancreatic adenocarcinoma, where an anti-apoptotic protein BCL-XL (not represented in our metabolic sgRNA library) was found to be a synthetic lethal partner of DHODH loss (9). Besides apoptosis, DHODH inhibition has previously been linked to increased sensitivity to ferroptosis. It has been proposed that DHODH substantially contributes to the reduction of the ubiquinone/ubiquinol pool, which protects against lipid peroxidation (33), although this interpretation has later been questioned (39). It seems that in our NSCLC models, DHODH is not a major contributor to the ubiquinone pool reduction, because respiration rate was not reduced in DHODH-deficient cells. One would expect respiration to be reduced upon DHODH loss if this contribution were substantial. Instead, we observed here that long-term DHODH loss at tumor-relevant uridine concentration increased, rather than decreased, respiration, consistent with previous findings in other cellular models at less physiological uridine settings (3, 18). Although acute DHODH inhibition in metabolically distinct contexts may yield different results, our chronic ablation under tumor-relevant uridine reflects the steady-state setting most relevant to therapeutic combination.

Our data indicate that the efficacy of pemetrexed/DHODH loss combination is not affected by environmental factors previously linked to reduced effectiveness of DHODH or TYMS targeting, such as increased uric acid level or decreased glucose concentrations (28, 36). Hence, the combination of DHODH disruption and pemetrexed induces robust apoptosis in NSCLC, insensitive to known limitations imposed by the tumor microenvironment. On the other hand, our study also demonstrates that only sustained inhibition of DHODH sensitizes to pemetrexed. This means that timing of the treatment regimen might need to be optimized, and invites development of new therapeutics with improved and sustained target engagement. Indeed, development efforts have been focused on improving specificity, as exemplified by newer DHODH inhibitors such as BAY2402234, which has a biological half-life of only 4.1 hours in mice (1, 4, 40). Still, combining new DHODH inhibitors featuring sustained DHODH engagement and pemetrexed remains a promising avenue, as it might avoid pitfalls previously observed for brequinar+5-FU in the context of colon carcinoma, where uridine-mediated reversal and in vivo toxicity were noted (41). None of those were observed here with pemetrexed. Finally, inhibitors of DHODH have already shown benefits in NSCLC models when combined with radiotherapy or doxorubicin (32, 42), suggesting that combinatorial DHODH targeting may have therapeutic utility across multiple NSCLC treatment contexts.

The limitation of our study is that all the cell models tested are KRAS mutated, and DHODH inhibition as a monotherapy is reportedly more effective in KRAS-mutated cancer (43). Hence, whether in RAS wild type NSCLC the loss of DHODH will also sensitize to pemetrexed remains a question. Regardless, KRAS is the most frequent oncogenic driver mutation in lung adenocarcinoma, so our findings are relevant to a large and clinically important fraction of NSCLC.

In summary, our study reveals that DHODH deficiency creates a selective vulnerability to N-glycosylation and to antifolate chemotherapy in NSCLC, mediated primarily through dependence on TYMS-catalyzed thymidylate production.

## Methods

### Experimental models

#### Cell lines and culture conditions

LL/2 (LLC1) murine Lewis lung carcinoma (*Kras*/*Nras* hypermutated) and A549 human lung adenocarcinoma (*Kras*^G12S^) cells were obtained from ATCC. HKP1 murine lung adenocarcinoma (*Kras*^G12D^) cells were kindly provided by Prof. Vivek Mittal (Weill Cornell Medicine, USA) (44). HKP1 cells were maintained in RPMI-1640 medium (Sigma-Aldrich), while LLC1 and A549 cells were cultured in DMEM (Sigma-Aldrich). DHODH KO cells were routinely cultured in medium supplemented with 204 µM uridine (U3003, Sigma-Aldrich), 10% fetal bovine serum, antibiotics, and 1 mM sodium pyruvate (P5280, Sigma-Aldrich). Assay-specific uridine concentrations are detailed in the respective sections. All cell lines were regularly tested for mycoplasma contamination using the MycoAlert Mycoplasma Detection Kit (Lonza).

### Generation of DHODH knockout cell lines

DHODH KO cell lines were generated in HKP1, LLC1, and A549 cells using ribonucleoprotein (RNP)-based CRISPR-Cas9 editing. Pre-assembled gRNA-Cas9 RNP complexes (Gene Knockout Kit v2, Synthego; guide RNAs (see Table S5 for sequences) were introduced into cells by electroporation using the Neon™ Transfection System (Thermo Fisher Scientific) with 10 μL tips. Electroporation parameters were as follows: 1150 V, 30 ms, 2 pulses for HKP1 cells; 1350 V, 30 ms, 1 pulse for LLC1 cells; and 1200 V, 30 ms, 2 pulses for A549 cells. Following electroporation, cells were divided into two fractions: one was used to assess editing efficiency in bulk populations by PCR and sequencing (see Table S5 for primers and PCR conditions), while the remaining cells were cryopreserved. Upon confirmation of successful editing, cryopreserved cells were recovered, single-cell sorted into 96-well plates, and clonally expanded. Target gene disruption in individual clones was validated by PCR, sequencing, and western blot analysis.

### Mice

Experiments were performed in 7-12 week-old C57Bl/6J mice (mix of males and females) obtained from established breeding colonies at the Czech Centre for Phenogenomics (Institute of Molecular Genetics, Czech Academy of Sciences). Animals were maintained under specific pathogen-free conditions in individually ventilated cages at 22 ± 2 °C and controlled humidity, with a 12-h light/dark cycle and ad libitum access to food and water. Animal health was monitored daily by investigators, animal-care personnel, and institutional veterinarians. All procedures were approved by the 3 and conducted in accordance with national guidelines for the care and use of laboratory animals.

### Mouse model of lung adenocarcinoma

Orthotopic lung tumors were induced in C57Bl/6J mice by the tail vein injection of 1 × 10^5^ HKP1 WT or DHODH KO cells expressing firefly luciferase. Tumor burden was monitored by bioluminescence imaging following intraperitoneal administration of D-luciferin (15 mg/mL; 10 µL g^−1^ body weight; Revvity) in anesthesia induced by isoflurane. Based on luminescence signal, mice were randomized into treatment groups at the start of treatment. Images were acquired using an Aura Lago X Spectral system (Spectral Instruments Imaging) with a 300-s exposure time, binning = 4, f-stop = 1.2, and a 25-cm field of view. Low-energy X-ray reference images were collected for anatomical alignment. Bioluminescence signals were quantified using Aura software and reported as a total photon flux (photons s^−1^).

### Subcutaneous human xenograft model

To establish subcutaneous tumors, 5 x 10^6^ A549 cells suspended in 100 µL of PBS were injected subcutaneously into the right flank of NSG mice obtained from established breeding colonies at the Czech Centre for Phenogenomics (Institute of Molecular Genetics, Czech Academy of Sciences). Once tumors became palpable, mice were randomized into treatment groups. Tumor dimensions were measured three times per week using digital calipers, and tumor volume was calculated using the standard formula: v = (length * width^2^ ) / 2. To evaluate tumor growth kinetics during treatment, tumor volumes were normalized to the tumor volume measured at the start of treatment (Day 0) and expressed as a fold change.

## Method details

### Cell proliferation assay (Crystal violet staining)

For each experiment, cells were seeded in 4 parallel wells of 96-well plates and allowed to attach overnight. The following day, the medium was replaced with fresh experimental medium prepared using dialyzed fetal bovine serum (dFBS) where indicated. After 72 h of incubation, cells were fixed with 4% paraformaldehyde for 30 min at room temperature, stained with 0.05% crystal violet for 60 min, and washed with PBS. The bound dye was solubilized in 1% SDS, and absorbance was measured at 595 nm using a microplate reader (Infinite M200, Tecan). Unless stated otherwise, all proliferation assays were run at 204 µM (50 µg/ml), where basal proliferation of parental and KO cells is equal.

### Auxotrophy measurements

To assess pyrimidine auxotrophy, parental and DHODH KO NSCLC cells were cultured in dFBS-containing medium supplemented with individual pyrimidine nucleosides or nucleobases at a final concentration of 100 µm. Cell proliferation was quantified after 72 h using the crystal violet assay described above. Rescue of proliferation in DHODH KO cells was interpreted as evidence of utilization of the supplemented pyrimidine metabolite through salvage pathway activity.

### Cell death analysis by flow cytometry

Cells were seeded in 2 parallel wells of 12-well plates at densities of 5 × 10^4^ cells per well for A549 and 3.5 × 10^4^ cells per well for HKP1 and LLC1. The following day (for HKP1 and A549), (or after 2 days for LLC1 cells) the medium was replaced with medium containing 20 μM uridine and dFBS, and cells were treated with pemetrexed for 48 h. After treatment, both adherent and non-adherent cells were collected, washed with PBS, and stained with Annexin V-FITC (Exbio, EXB0024) and propidium iodide (PI; BD Biosciences, Cat. No. 556547) for 15 min at room temperature in the dark according to the manufacturer’s instructions. Samples were kept on ice until analysis. Flow cytometry was performed using a BD LSRFortessa™ Cell Analyzer. Early apoptotic (Annexin V^+^/PI^−^), late apoptotic/secondary necrotic (Annexin V^+^/PI^+^), and necrotic (Annexin V^−^/PI^+^) populations were combined to calculate total cell death. Data were analyzed using FlowJo v10.10.0 software.

### Drug-gene interaction analysis

Within each experiment, values (absorbance for proliferation; fraction of living cells, 1 − %dead/100, for cell death) were normalized to the corresponding untreated sample, giving the fraction remaining at dose d:

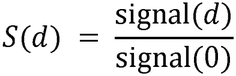

Each column is one independent biological experiment; parental and DHODH-KO experiments were unpaired (n = 3 per genotype, except n = 4 for LLC1 pemetrexed proliferation and A549 pemetrexed cell death). The knockout-alone effect was

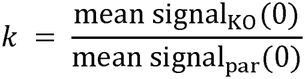

Under a multiplicative (Bliss) null, the expected and observed values for KO cells relative to untreated parental cells are *k* × *S*_par_(*d*) and *k* × *S*_*KO*_(*d*), so

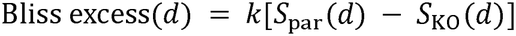

with positive values indicating greater-than-expected sensitivity of the knockout. Loewe additivity was not used, as dose equivalence is undefined for a genetic perturbation.

Doses at which mean parental S fell below 0.20 were excluded. S was averaged per experiment over the remaining doses and genotypes compared by a two-sided, unpaired Welch t-test, with the excess and its 95% confidence interval scaled by k, treated as fixed. Departure across doses was tested as the genotype × dose interaction in a linear mixed model,

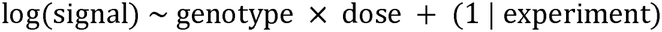

with dose categorical, fitted on the untreated baseline plus the informative-window doses and signal floored at 0.005, by F-test with Satterthwaite degrees of freedom. P values from both tests were Benjamini–Hochberg adjusted across the twelve cell line × drug × readout comparisons. IC50 values were obtained by linear interpolation on log10(dose) of the mean S curve and reported as a bound where the 50% point fell outside the tested range; the IC50 fold shift is the parental IC50 divided by the KO IC50. Pemetrexed concentrations are given in µM and raltitrexed in nM. Analyses used R 4.5.3 with lme4 2.0.6, lmerTest 3.2.1 and ggplot2 4.0.3.

### Clonogenic assay

Cells were seeded in two parallel wells of 6-well plates at a density of 400 cells per well and allowed to attach for 24 h. The medium was then replaced with fresh medium containing dFBS, supplemented with either 20 or 204 µM uridine and the indicated concentrations of pemetrexed. For experiments involving prolonged DHODH inhibition, cells were pretreated with brequinar for 3 weeks before seeding for the clonogenic assay, and brequinar was maintained during the pemetrexed treatment period as indicated. After 3 days of drug exposure, the treatment medium was removed and replaced with drug-free medium. Cells were then cultured for an additional 3 days (HKP1) or 7 days (LLC1 and A549) to allow colony formation. Colonies were fixed in 4% formaldehyde in PBS for 20 min and stained with 0.05% Giemsa solution and their area quantified. All relevant assays were independently performed at least three times.

### Metabolite analysis

HKP1 (2 × 10^6^) or LLC1 and A549 (3 × 10^6^) parental and DHODH KO cells were seeded and allowed to adhere overnight. Cells were then treated with brequinar, pemetrexed, or a combination of both (concentrations as indicated in the figure legends) for 24 h in medium supplemented with 20 µM uridine and dFBS. For intracellular metabolite extraction, cells were washed twice with pre-chilled physiological saline solution (0.9% NaCl) to remove residual culture medium. Plates were placed on ice, and cellular metabolism was rapidly quenched by adding 500 µL of ice-cold extraction solvent (40:40:20 acetonitrile:methanol:water, v/v/v, containing 0.1% formic acid) spiked with ^13^C,^15^N-Taurined, and samples were immediately immersed in liquid nitrogen for 30 s. Cells were then scraped, and the resulting suspension was transferred into pre-chilled microcentrifuge tubes maintained on dry ice. Samples were vortexed and stored overnight at −80°C to enhance metabolite extraction. The following day, samples were centrifuged at 15,000 × g for 20 min at 4°C. The clarified supernatant containing polar metabolites was transferred to new pre-chilled tubes. The remaining pellet was retained for protein quantification to enable normalization of metabolite abundance. Extracts were dried under vacuum using a SpeedVac concentrator at 37°C for approximately 3-4 h and resuspended in 70µL ACN:Water (1:1) for LC-MS analysis.

All analysis was performed with Agilent 1290 Infinity II Bio UPLC coupled in-line with quadrupole time of flight mass analyzer (timsQTOF PRO, Bruker Daltonics). The samples were submitted to a HILIC separation as described (45), using an ACQUITY Premier BEH Amide column (100 mm×2.1 mm, 1.7 μm particles, Waters) coupled to an ACQUITY UPLC BEH Amide VanGuard pre-column (5 × 2.1 mm; 1.7 μm, Waters, Milford, MA, USA). The mobile phases were comprised of an aqueous buffer (20 mM ammonium carbonate in LC-MS grade water, pH 9.48) and acetonitrile. Mobile phase A 90:10 buffer/acetonitrile and mobile phase B 10:90 buffer/acetonitrile were set as gradient at: 0 min 99% B, 2 min 99% B, 8 min 60% B, 10 min 60% B, 12 min 45% B, 17 min 99% B, 17 to 20 min at 99% B to re-equilibrate the column at flow rate of 0.200 mL/min. The injection volume is 2 µL, the column is kept at the temperature of 40 °C and the autosampler at 10 °C.

The data acquisitions was done in positive and negative mode, mass calibration was performed by direct injection of Agilent ESI-L low concentration Tuning Mix:Sodium Formate (2:1 v/v), mass error 0.1 ppm was obtained by peak zooming range of ±0.1% for 9 sodium formate adducts and 3 Tune Mix reference compounds with HPC calibration mode. Source parameters were set as following, 500 V end plate offset, 4200 V capillary voltage, 2.2 bar nebulizer gas, 10.0 L/min dry gas and 220°C dry temperature. Scan range was set for 20-700 Da at bbCID scan mode with stepping (collision energies MS 7.0 eV and MS/MS 40.0 eV). Tunning parameters were -60.0 V Δtransfer deflection 1, 200 Vpp RF funnel 1, 200 Vpp RF funnel 2, 7.0 eV at low m/z 50 quadrupole ion energy, 50 eV collision cell energy, 20.4 to 46.0 µs transfer time, 200 to 450.0 Vpp collision RF ramp, 3.0 µs pre pulse storage (46).

Data processing was performed at TASQ (2025.1.1 7c91baf6, Bruker Daltonics GmbH & Co.) targeting 25 analytes. Area and height threshold were set as 1500 and 900, 3 and 7ppm as narrow and wide mass error, 6 mDa extracted ion chromatogram width (EIC) for each ion of the fine isotope structure, 1000mSigma tolerance. Molecular formula, expected m/z, diagnostic ions (Nminimum=2), retention time, mSigma scoring, were used for integration. Data was cross-checked with pure standards.

### Metabolite profiling in tumor interstitial fluid and plasma

Tumor interstitial fluid (TIF) and plasma were collected according to a previously published protocol (17), with minor modifications. Briefly, mice were deeply anesthetized by intraperitoneal injection of a mixture of Rometar (xylazine hydrochloride, 20 mg/mL; Bioveta, Czech Republic) and Zoletil 100 (tiletamine hydrochloride/zolazepam hydrochloride, 50 mg/mL + 50 mg/mL; Virbac), diluted in PBS at a ratio of 2:1:7 (v/v/v). A total volume of 200 μL per mouse was administered. Blood was collected by cardiac puncture for plasma isolation. Tumor-bearing lungs were then excised, rinsed briefly in ice-cold saline (150 mM NaCl), and gently blotted dry using Whatman filter paper. For each biological sample, lungs from 4-5 mice were pooled and placed on a mesh to collect TIF, while plasma obtained from the same mice was pooled to generate the corresponding plasma sample. All subsequent steps for TIF and plasma collection were performed as previously described (17). For metabolite extraction, 5 μL of each sample or external standard mixture (approximately 5 mM-1 μM) was combined with 45 μL of extraction solvent consisting of acetonitrile:methanol:formic acid (75:25:0.1, v/v/v) containing isotopically labeled internal standards (see Methods). Samples were vortexed for 15 min at 4 °C and centrifuged at 16,000 × g for 10 min at 4 °C. Subsequently, 20 μL of the clarified supernatant was subjected to LC-MS analysis. LC-MS instrumentation and acquisition parameters were used as previously described (47).

Metabolites were identified using XCalibur 2.2 software (Thermo Fisher Scientific, Waltham, MA, USA) based on accurate mass (±5 ppm) and retention time (±0.5 min) by comparison with external chemical standards. The external standards were also used to determine metabolite-specific limits of detection, which ranged from 100 nM to 3 μM. Metabolite quantification was performed using either stable isotope dilution or external calibration. Metabolites with corresponding isotopically labeled internal standards were quantified by stable isotope dilution. For metabolites lacking labeled internal standards, peak areas were normalized to a labeled amino acid internal standard with a similar retention time and quantified using external calibration curves generated from serial dilutions of external standards. Calibration curves showed excellent linearity (R^2^ ≥ 0.95). Metabolites below the limit of detection or failing quality control criteria were excluded from further analysis.

### Western blotting

Cell pellets were washed twice with ice-cold PBS and lysed in RIPA buffer (20 mM Tris-HCl, pH 7.5; 150 mM NaCl; 1 mM EDTA; 1 mM EGTA; 1% NP-40; 0.5% sodium deoxycholate; 0.1% SDS) with protease and phosphatase inhibitors cocktails (1% v/v each). Lysates were centrifuged at 16,000 × g for 5 min at 4 °C, and protein concentrations were determined by BCA assay. 40 µg of protein per sample were resolved by 12% SDS-PAGE gels and transferred to nitrocellulose membranes. Membranes were blocked, incubated with primary antibodies, and detected with HRP-conjugated secondary antibodies (see Resources Table S6) using chemiluminescence.

### Extracellular flux analysis

Cells were cultured under experimental conditions in medium supplemented with dFBS and 20 µM uridine to maintain physiological nucleotide levels. Cells were seeded in XF96 microplates in 6 parallel wells per sample at 1.5 × 10^4^ cells per well, and incubated overnight at 37 °C in 5% CO_2_ to allow cell attachment and recovery. On the day of the assay, cells were washed twice and incubated in DMEM base medium supplemented with 10 mM glucose, 1 mM pyruvate, and 2 mM glutamine (pH 7.4) for 60 min at 37 °C in a non-CO_2_ incubator. The oxygen consumption rate (OCR) was measured using the Seahorse XF96 extracellular flux analyzer (Agilent Technologies) with sequential injections of 1.5 µM oligomycin, 2 µM FCCP, and 1 µM rotenone/antimycin A. For extracellular acidification rate (ECAR) measurements using the Seahorse XF Glycolysis Stress Test, cells were washed twice and incubated for 60 min at 37 °C in a non-CO_2_ incubator in glucose-free DMEM base medium supplemented with 2 mM glutamine (pH 7.4). ECAR was measured following sequential injections of 10 mM glucose, 1.5 µM oligomycin, and 50 mM 2-deoxy-D-glucose (2-DG). OCR and ECAR values were normalized to cell number determined by Hoechst staining using Cytation5 Cell Imaging Software, with a normalization factor of 2 × 10^4^ cells.

### Loss-of-function CRISPR screen

#### Lentiviral production and library infection

Lentiviral production: The Mouse CRISPR Metabolic Gene Knockout Library (Addgene #160129, gift of K. Birsoy) (22) was amplified in Endura™ electrocompetent cells (Lucigen, #60242-1) following the manufacturer’s instructions. For lentivirus production, HEK293T cells were cultured in high-glucose DMEM (D6429, Sigma-Aldrich) supplemented with 10% FBS and antibiotics until confluent, then seeded at 4 × 10^6^ cells per 100-mm dish. High-titer lentivirus was generated by transfecting six 100-mm dishes with the pooled sgRNA library (23.4 µg) together with the packaging plasmids psPAX2 (15.6 µg; Addgene #12260) and pMD2.G (7.8 µg; Addgene #12259) using Lipofectamine™ 3000 (Invitrogen, #L3000008) at a 3:2:1 DNA ratio. Six hours post-transfection, the medium was replaced with fresh growth medium. Viral supernatant was collected 48 h after transfection, centrifuged at 800 × g for 5 min at 4 °C, and filtered through a 0.45-µm membrane. Lentiviral particles were concentrated using PEG-it™ Virus Precipitation Solution (System Biosciences, LV810A-1) according to the manufacturer’s instructions.

#### Pooled CRISPR-Cas9 screen

LLC1 and HKP1 cells were transduced with the pooled sgRNA library at a multiplicity of infection (MOI) of 0.3 using pre-titred lentiviral particles in the presence of 8 µg/mL polybrene (Millipore, TR-1003-G). Transduced cells were spinfected at 800 × g for 90 min at 32 °C and subsequently incubated for 5-6 h before replacement with fresh medium. Forty-eight hours post-infection, cells were selected with puromycin (2 µg/mL) for 5 days to eliminate non-transduced cells, and a fraction of the population (1.15 × 10^7^ cells) was collected to establish baseline sgRNA representation (Day 0) for both parental and DHODH-knockout populations. The remaining cells were maintained in medium containing dFBS and allowed to expand for 14 population doublings under three experimental conditions: parental + uridine, parental + uridine + 5 µM brequinar, and DHODH KO + uridine. Uridine was supplied at 20 µM in LLC1 and at 5 µM in HKP1 cells, both within the range measured in NSCLC TIF.

Genomic DNA was extracted using the DNeasy Blood & Tissue Kit (Qiagen, #69506). sgRNA cassettes were one-step PCR-amplified using Illumina-compatible primers and NEBNext® Ultra™ II Q5® Master Mix (NEB, #M0544), utilizing the primer sequences and thermocycling conditions detailed in Table S7. PCR products were sequentially purified using the QIAquick PCR Purification Kit (Qiagen, #28104) and the QIAEX II Gel Extraction Kit (Qiagen, #20021). Amplicon size and purity were confirmed using the 5200 Fragment Analyzer system (Agilent Technologies), and DNA concentration was measured with a NanoDrop 8000 spectrophotometer (Thermo Fisher Scientific).

#### Next-Generation Sequencing and CRISPR screen data analysis

Purified PCR amplicons were sequenced on the Illumina NextSeq 2000 platform using the NextSeq 1000/2000 P1 Reagent Kit, generating ∼100 million clusters (Read 1: 160 nt; Read 2: 160 nt; Index 1: 8 nt; no Index 2) with a 20% PhiX spike-in. Approximately 20 million paired-end reads containing sgRNA sequences were obtained per sample. Per-base sequence quality was assessed with FastQC v0.12.0 and aggregated across samples with MultiQC v1.24 (48). sgRNA read counts were generated for parental and DHODH-KO samples with the MAGeCK v0.5.9.5 count module (23) and normalized to a panel of 50 intergenic control sgRNAs (--norm-method control). Gene-level selection was modeled with the MAGeCK mle module (49), applied separately to the parental and DHODH-KO datasets, using the day-0 sample as the baseline in each design matrix. MAGeCK-MLE reports a per-gene β score (analogous to a log2 fold change in differential expression) where positive and negative values indicate positive and negative selection, respectively; significance was estimated with 10 permutation rounds. Quality-control and analysis outputs were inspected in VISPR v0.4.14 (49). Additional statistical analyses were performed in R v4.3.2. Genes with a false discovery rate (FDR) < 0.1 were considered significant. Hits were called relative to the parental control condition: a gene was scored as selectively depleted when it reached permutation FDR < 0.1 with β < 0 in the given condition and Δβ (condition minus parental control) < 0, and as a resistance gene when it reached FDR < 0.1 with β > 0 and Δβ > 0; genes meeting the two rules in opposite directions in the two conditions were recorded as discordant. Shared and condition-unique hits between the parental and DHODH-KO screens were visualized with UpSetR v1.4.1 (50), and waterfall plots of β scores were generated with ggplot2 v3.5.1 (51), with significant hits highlighted.

### DepMap CRISPR co-dependency analysis

CRISPR-Cas9 gene-effect scores (Chronos; CRISPRGeneEffect.csv, 1,361 human cancer cell lines × 18,434 genes) were downloaded from the DepMap Portal (DepMap Public 26Q3+Score release; https://depmap.org/portal/) and analyzed in R v4.3.2, with figures generated using ggplot2 v4.0.1 (51-53). Murine screen hits from LLC1 and HKP1 (Tables S2 and S3) were mapped to human HGNC orthologs using babelgene v22.9 (HGNC Comparison of Orthology Predictions) with curated HGNC symbol updates for renamed genes (Fdx1l to FDX2), yielding 100% coverage of the 59 cross-line hits and 8 core hits in the 26Q3 gene-effect matrix.

Co-dependency with DHODH was quantified as the Pearson correlation coefficient (r) between each gene’s Chronos gene-effect profile and that of DHODH across all cancer cell lines (up to n = 1,361; PGAM1 n = 225, DHFR n = 1,243) using pairwise complete observations. Hit r values were benchmarked against the background distribution of r for the remaining 18,433 genes, with the 95th percentile of that distribution used as the reference threshold.

### Use of AI in data analysis

Analysis scripts for the CRISPR screen, DepMap co-dependency and drug-gene interaction analyses were written and edited with assistance from Claude (Anthropic). All code was reviewed by the authors and all reported outputs were verified against the source data.

### Statistical Analysis

All data are presented as mean ± SEM from n ≥ 3 independent biological experiments, unless otherwise indicated. Technical replicates were averaged within each independent experiment. For cell proliferation assays, values were normalized to the average value of the corresponding untreated control cells within each experiment. Statistical analyses were performed using GraphPad Prism 10.4.2. Comparisons between two independent groups were performed using an unpaired two-tailed Student’s t-test. For experiments involving multiple groups with one independent variable, statistical significance was determined using one-way ANOVA, followed by appropriate post hoc multiple-comparison testing where applicable. For experiments involving two independent variables, two-way ANOVA followed by appropriate post hoc multiple-comparison testing was used. A p-value < 0.05 was considered statistically significant. Statistical significance is indicated as follows: *p < 0.05; **p < 0.01; ***p < 0.001; ****p < 0.0001; ns, not significant.

## Data availability

Data from CRISPR screening and metabolomics are provided with the manuscript. All other data will be provided upon request.

## Acknowledgements

We acknowledge the financial support from the Czech Science Foundation (26-21754S, JR), MSCA (101027977 - MetaCross, KR), EMBO (5068, KR), MSCA WIDERA (101068637 - EC-InterCom, PH), MEYS and ERDF/ESF (CZ.02.01.01/00/22_010/0008608, JWS), GAUK (272823, AA; 165124, IM; 591826, PJ) and by funding from the Czech Academy of Sciences to the Institute of Biotechnology (RVO86652036). M.G.V.H. additionally acknowledges funding from R35CA242379, P30CA014051, the Ludwig Center at MIT, and the MIT Center for Precision Cancer Medicine.

We acknowledge CF SMS of CIISB, Instruct-CZ Centre, supported by MEYS CR (LM2023042) and European Regional Development Fund-Project „Innovation of Czech Infrastructure for Integrative Structural Biology” (No. CZ.02.01.01/00/23_015/0008175) via the Centre for Molecular Structure at the Institute of Biotechnology; Czech Centre for Phenogenomics at the Institute of Molecular Genetics supported by the Czech Academy of Sciences (RVO68378050) and by MEYS CR (LM2023036) and the Imaging Methods Core Facility of Faculty of Science, Charles University at BIOCEV.

## Author contributions

Conceptualization: JR, KR; Investigation: AA, PJ, JWS, PH, ON, IM, MM, AS-Z, RJ, RS, JR, KR; Writing - Original Draft: AA, JR, KR; Writing - review & editing: All authors; Supervision: MGVH, JR, KR.

## Declaration of generative AI use

During the preparation of this work the authors used Claude (Anthropic) to improve the language, grammar, and readability of the manuscript and to edit scripts for bioinformatic analysis. The authors reviewed and edited all content as needed and take full responsibility for the content of the published article.

## List of abbreviations

ATP: Adenosine triphosphate
Cas9: CRISPR-associated protein 9
CTP: Cytidine triphosphate
DHFR: Dihydrofolate reductase
DHODH: Dihydroorotate dehydrogenase
DMEM: Dulbecco’s Modified Eagle Medium
dTMP: Deoxythymidine monophosphate
GART: Glycinamide ribonucleotide formyltransferase
HPLM: Human Plasma-Like Medium
IP: Intraperitoneal
IV: Intravenous
KO: Knockout
LC-MS: Liquid chromatography-mass spectrometry
LLC1: Lewis lung carcinoma 1
NSCLC: Non-small cell lung cancer
OCR: Oxygen consumption rate
ECAR: Extracellular acidification rate
PARP: Poly (ADP-ribose) polymerase
PBS: Phosphate-buffered saline
PCR: Polymerase chain reaction
PRPP: Phosphoribosyl pyrophosphate
RNA: Ribonucleic acid
sgRNA: Single guide RNA
SCLC: Small cell lung cancer
TIF: Tumor interstitial fluid
TYMS: Thymidylate synthase
UMP: Uridine monophosphate
UTP: Uridine triphosphate
BRQ: Brequinar
PEM: Pemetrexed
CBA: Carbamoyl aspartate
DHO: Dihydroorotate
dUMP: Deoxyuridine monophosphate
dFBS: Dialyzed fetal bovine serum
FDR: False discovery rate
MOI: Multiplicity of infection
OGT: O-GlcNAc transferase
SEM: Standard error of the mean
NSG: NOD scid gamma mouse
UDP-GlcNAc: Uridine diphosphate
N-acetylglucosamine

## Supplementary figure legends

**FIGURE S1.**
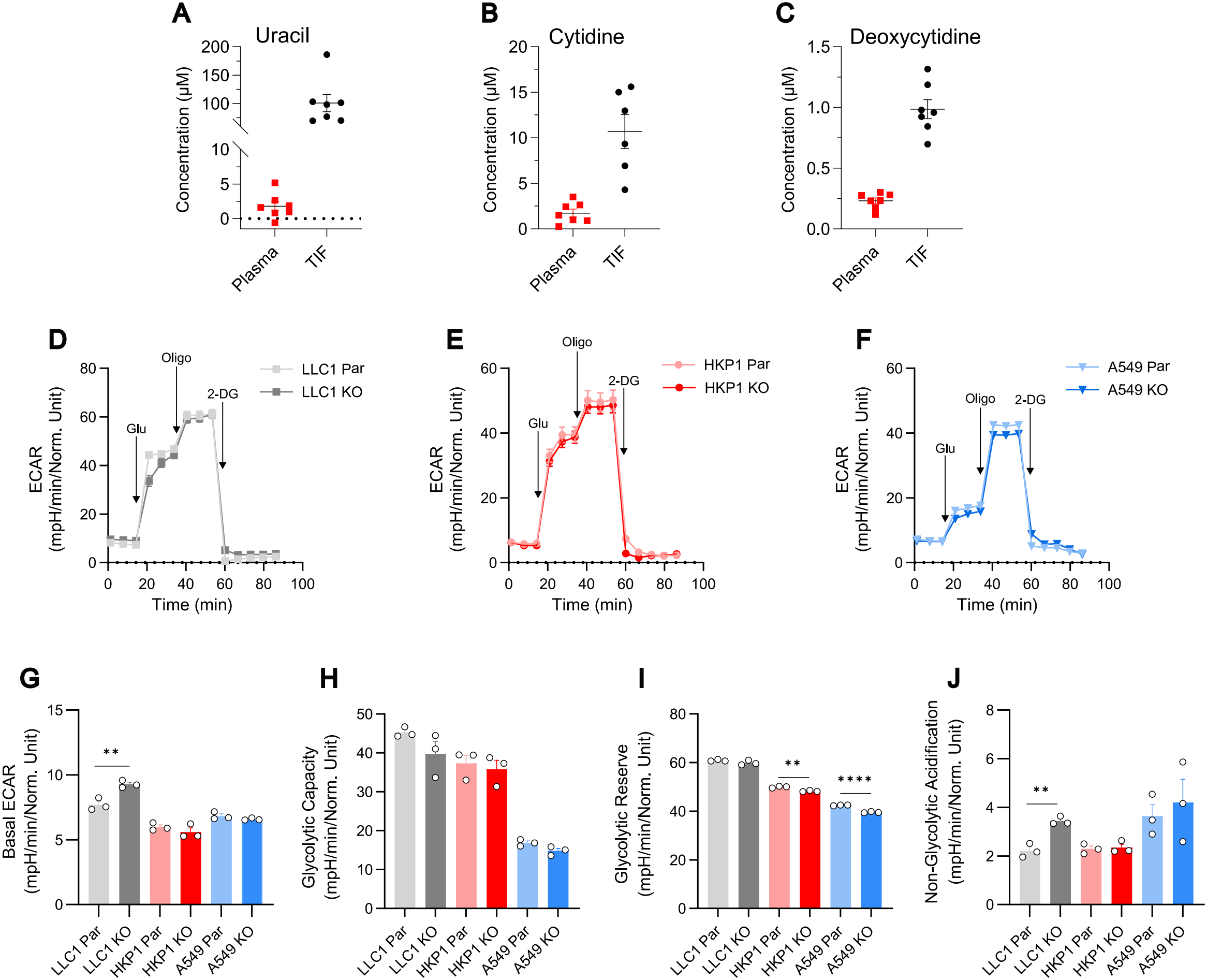
TUMOR intestinal fluid concentrations and EICAR Measurements. (A–C) Concentrations of the pyrimidine metabolites uracil (A), cytidine (B), and deoxycytidine (C) measured in plasma and tumor interstitial fluid (TIF). Data are presented as individual samples with mean ± SEM. (D–F) Real-time extracellular acidification rate (ECAR) profiles of parental (Par) and DHODH knockout (KO) LLC1 (D), HKP1 (E), and A549 (F) cells measured using the Seahorse XF Glycolysis Stress Test. Cells were cultured in medium supplemented with 20 µM uridine. ECAR was monitored under basal conditions and following sequential injections of glucose (Glu), oligomycin (Oligo), and 2-deoxy-D-glucose (2-DG). (G–J) Quantification of basal ECAR (G), glycolytic capacity (H), glycolytic reserve (I), and non-glycolytic acidification (J), derived from the ECAR profiles shown in (D–F). All parameters were normalized to cell number. Data are presented as mean ± SEM (n = 3). Statistical significance was determined using an unpaired Student’s t-test; **P < 0.01, ****P < 0.0001.

**FIGURE S2.**
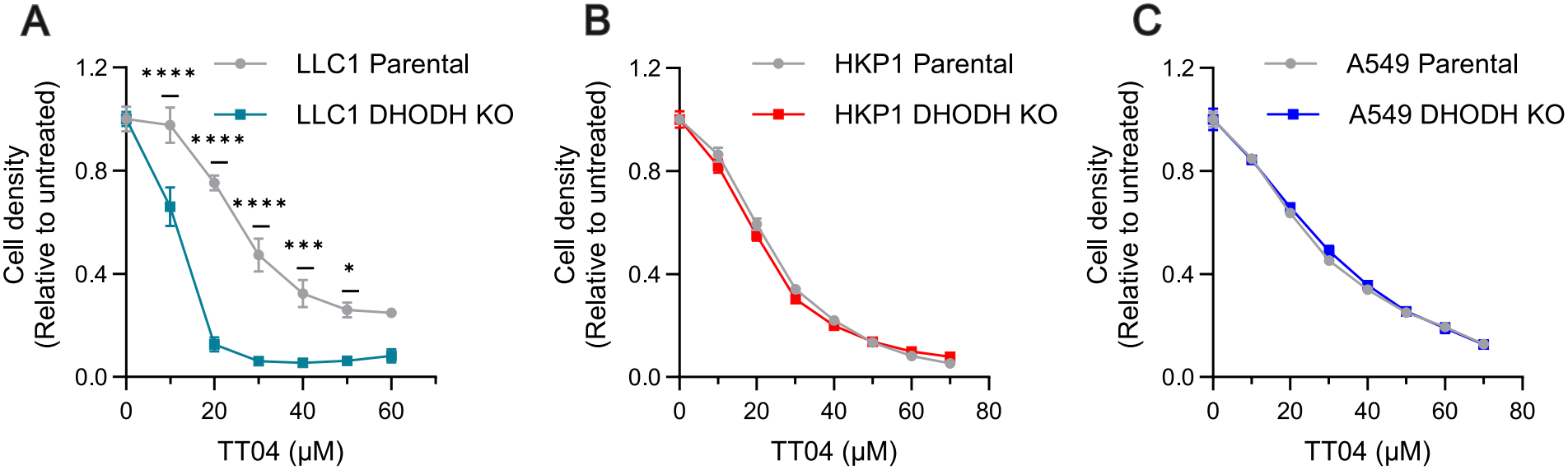
Effect of OGT Inhibition on parental and DHODH-deficient NSCLC cells. (A–C) Relative cell density of parental and DHODH KO LLC1 (A), HKP1 (B), and A549 (C) cells following treatment with increasing concentrations of the OGT inhibitor TT04, assessed via crystal violet staining. Data represent the mean ± SEM (n = 3); *P < 0.05, ***P < 0.001, ****P < 0.0001, two way ANOVA.

**FIGURE S3.**
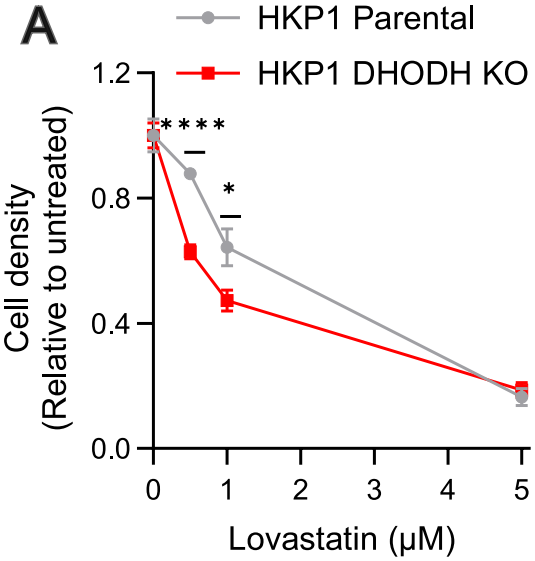
Pharmacological inhibition of the mevalonate pathway in DHODH-deficient NSCLC cells. (A) Relative cell density of parental and DHODH KO HKP1 cells following treatment with increasing concentrations of lovastatin, an inhibitor of the mevalonate pathway. Cell density was normalized to the corresponding untreated control. Data are presented as mean ± SEM (n = 3). Statistical significance was determined by two-way ANOVA; *P < 0.05, ****P < 0.0001.

**FIGURE S4.**
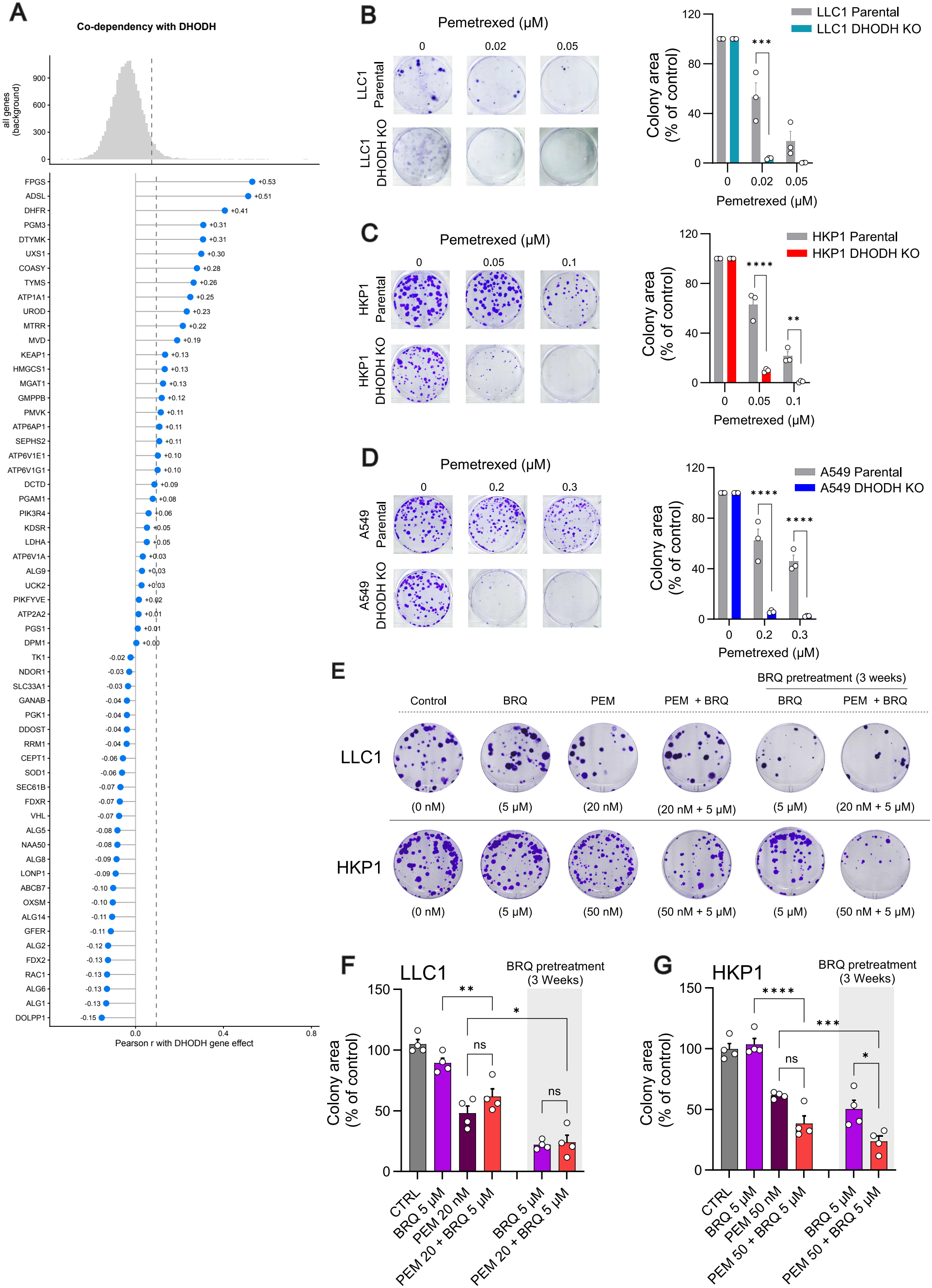
DepMap co-dependency of CRISPR screen hits and clonogenic survival of NSCLC cells. (A) Pan-cancer co-dependency between DHODH and each of the 59 cross-line CRISPR screen hits, quantified as the Pearson correlation (r) of Chronos gene-effect profiles across human cancer cell lines in DepMap Public 26Q3+Score (Chronos; up to n = 1,361 lines; PGAM1 n = 225, DHFR n = 1,243). Genes are ordered by descending r. The top histogram shows the genome-wide background distribution of DHODH r across all 18,433 other genes; the dashed vertical line, shown in both panels, indicates the 95th percentile of the background. (B–D) Representative images (top) and corresponding quantification (bottom) of clonogenic survival assays for parental and DHODH KO LLC1 (B), HKP1 (C), and A549 (D) cells cultured in medium supplemented with 204 µM uridine. Cells were treated with the indicated concentrations of pemetrexed, and colony formation was assessed by crystal violet staining. Colony area is expressed as a percentage of the untreated (0 µM) control for each respective genotype. Data are presented as mean ± SEM (n = 3). Statistical significance was determined by two-way ANOVA; **P < 0.01, ***P < 0.001, ****P < 0.0001. (E, F, G) Clonogenic survival of LLC1 and HKP1 cells cultured in medium supplemented with 20 µM uridine, and treated with BRQ, PEM, or their combination, as indicated. For BRQ-pretreated conditions, cells were cultured with BRQ for 3 weeks before seeding for the clonogenic assay, and BRQ was maintained during subsequent PEM treatment. Representative colony images are shown in (E), and colony area was quantified for LLC1 (F) and HKP1 (G). Colony area is expressed as a percentage of the untreated control. Data are presented as mean ± SEM (n = 4). Statistical significance was determined by one-way ANOVA; ns, not significant; *P < 0.05, **P < 0.01, ***P < 0.001, ****P < 0.0001.

**FIGURE S5.**
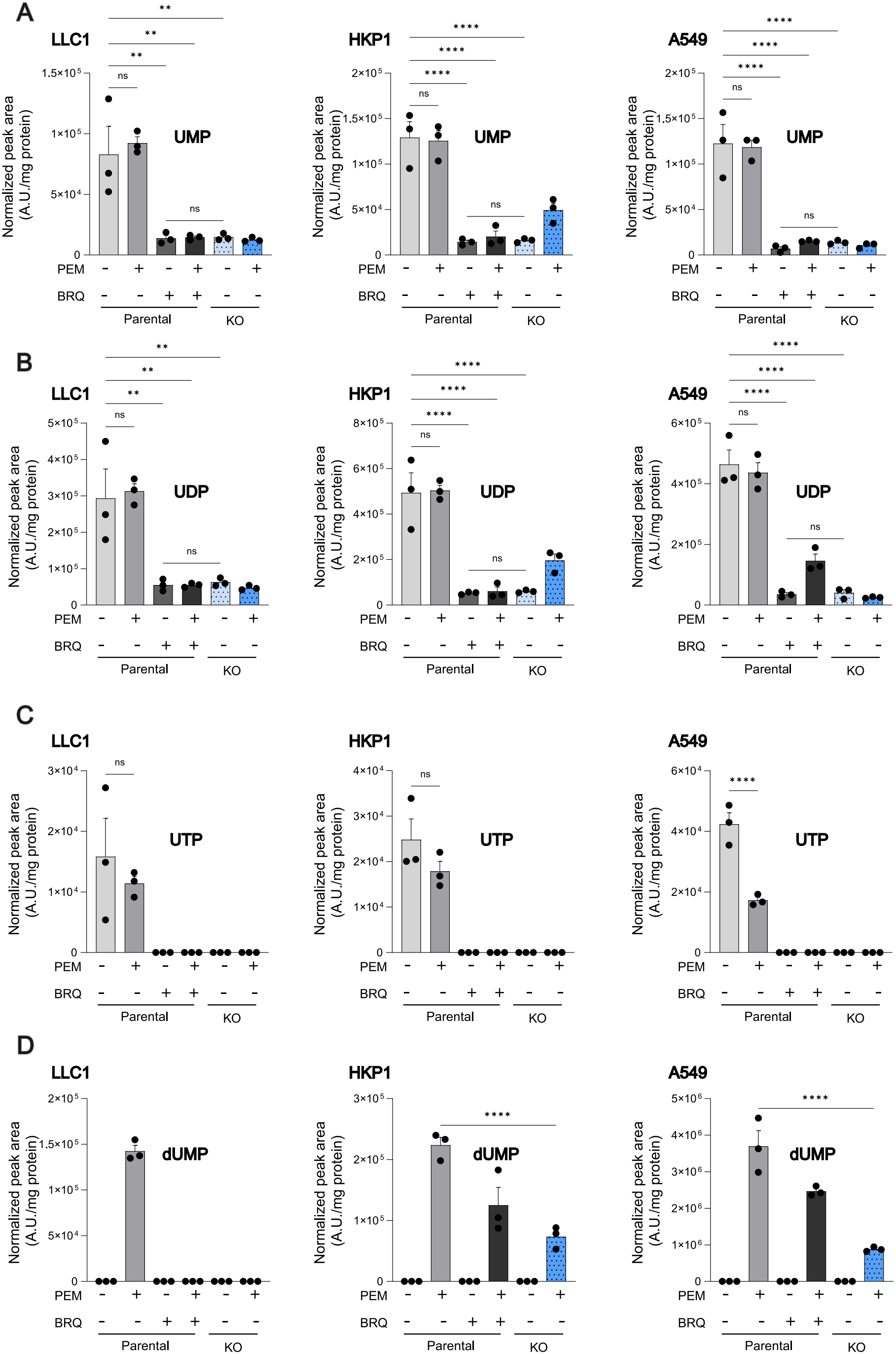
Effect of pemetrexed treatment and DHODH disruption on nucleotide levels in NSCLC cells. (A–D) Targeted LC–MS analysis of parental and DHODH KO LLC1, HKP1, and A549 cells treated with PEM, BRQ, or their combination, as indicated. Normalized peak areas of UMP (A), UDP (B), UTP (C), and dUMP (D) are shown. Peak areas were normalized to total protein content. Data are presented as mean ± SEM (n = 3). Statistical significance was determined by one-way ANOVA with multiple-comparisons testing; ns, not significant; *P < 0.05, **P < 0.01, ***P < 0.001, ****P < 0.0001.

**FIGURE S6.**
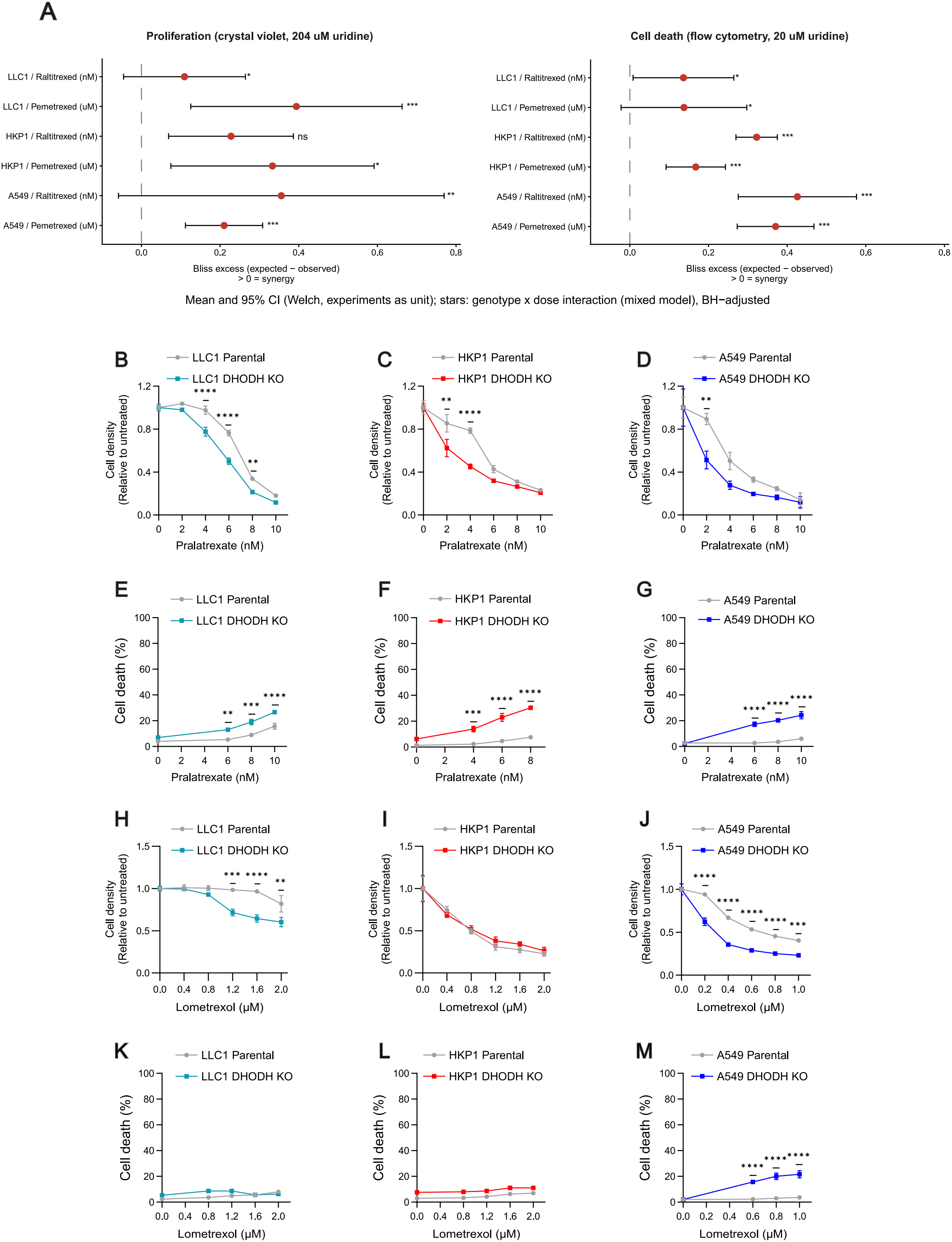
Evaluating the sensitivity of DHODH-deficient NSCLC cells to DHFR and GART inhibition. (A) Bliss synergy analysis of DHODH loss combined with pemetrexed or raltitrexed in LLC1, HKP1, and A549 cells, calculated for proliferation at 204 µM uridine (top, crystal violet staining, data from Fig. 5B-D and 7B-D) and for cell death at 20 µM uridine (bottom, flow cytometry, data from Fig. 5E-G and 7E-G). Positive values indicate synergy, and the dashed line marks additivity. Data represent the mean (n = 3 independent experiments) with 95% confidence interval (Welch). (*P < 0.05, **P < 0.01, ***P < 0.001, mixed model, Benjamini-Hochberg). (B–D) Relative cell density of parental and DHODH KO LLC1 (B), HKP1 (C), and A549 (D) cells following treatment with the indicated concentrations of pralatrexate. Cell density was assessed by crystal violet staining. (E–G) Flow cytometric quantification of cell death in parental and DHODH KO LLC1 (E), HKP1 (F), and A549 (G) cells treated with increasing concentrations of pralatrexate. (H–J) Relative cell density of parental and DHODH KO LLC1 (H), HKP1 (I), and A549 (J) cells following treatment with the indicated concentrations of lometrexol, assessed by crystal violet staining. (K–M) Flow cytometric quantification of cell death in parental and DHODH KO LLC1 (K), HKP1 (L), and A549 (M) cells treated with increasing concentrations of lometrexol. Data are presented as mean ± SEM (n = 3). Statistical significance was determined by two-way ANOVA; *P < 0.05, **P < 0.01, ***P < 0.001, ****P < 0.0001.

**FIGURE S7.**
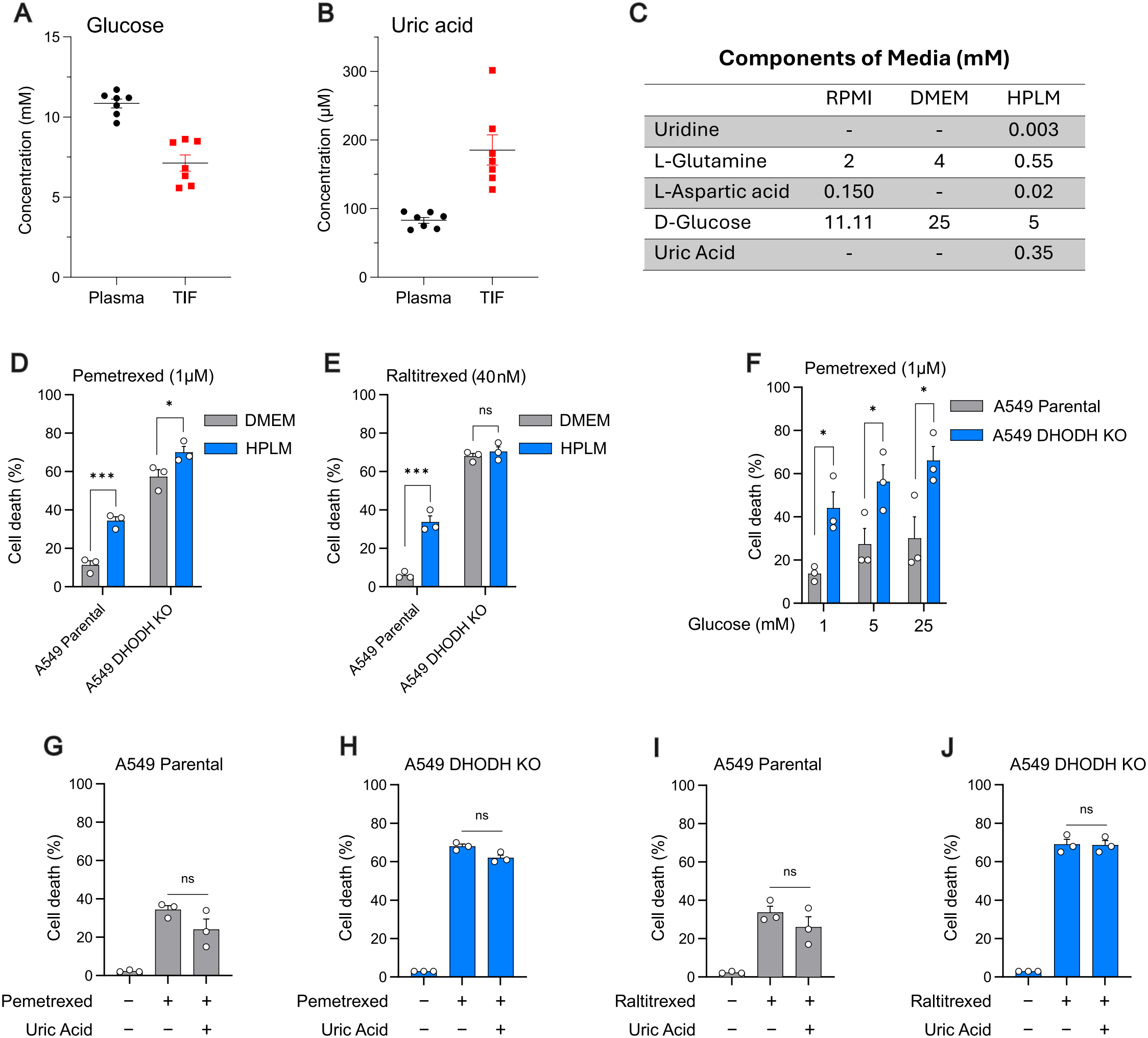
DHODH-loss-induced sensitization to antifolates is preserved in tumor-like nutrient conditions. (A, B) Concentrations of glucose (A) and uric acid (B) measured in plasma and tumor interstitial fluid (TIF). Data are presented as individual samples with mean ± SEM. (C) Concentrations (mM) of selected metabolites in standard culture media (RPMI and DMEM) and Human Plasma-Like Medium (HPLM). (D, E) Flow cytometric quantification of cell death in A549 parental and DHODH KO cells following treatment with 1 µM pemetrexed (D) or 40 nM raltitrexed (E). Cells were cultured in either standard DMEM or HPLM to assess the impact of the nutrient environment on drug sensitivity. (F) Flow cytometric quantification of cell death in A549 parental and DHODH KO cells treated with 1 µM pemetrexed in DMEM containing different glucose concentrations (1, 5, and 25 mM). (G–J) Flow cytometric quantification of cell death in A549 parental (G, I) and DHODH KO (H, J) cells treated with 1 µM pemetrexed (G, H) or 40 nM raltitrexed (I, J) in the presence or absence of uric acid, as indicated. For all cell-based experiments (D–J), cells were cultured in medium supplemented with 20 µM uridine. Data are presented as mean ± SEM (n= 3). Statistical significance was determined by two-way ANOVA; ns, not significant; *P < 0.05, ***P < 0.001.

**FIGURE S8.**
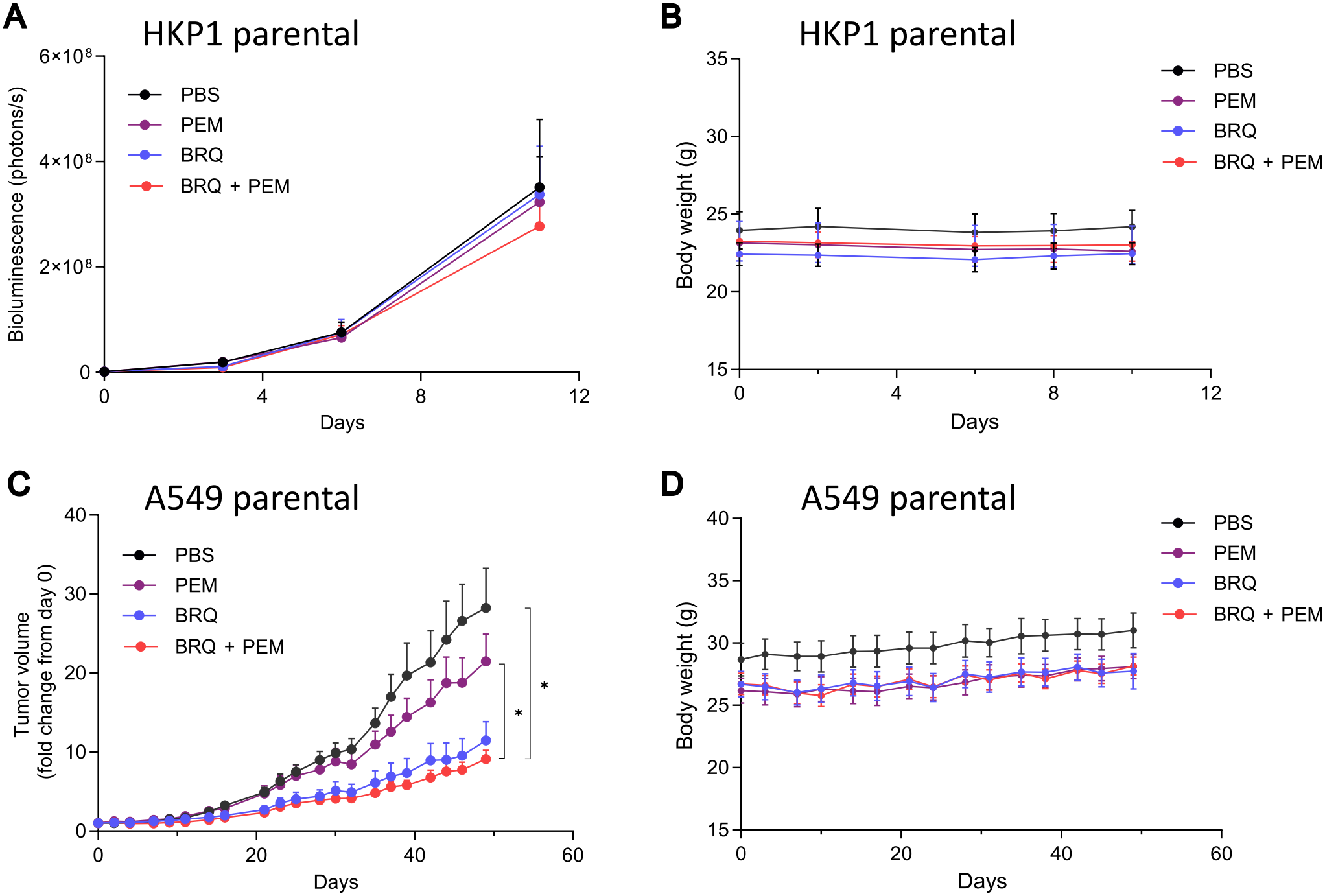
In vivo efficacy of pemetrexed, brequinar and their combination in lung and subcutaneous tumor models. (A) Tumor growth in mice bearing parental HKP1 lung tumors. Bioluminescence signals were quantified as total photon flux (photons/s) over time in mice treated with PBS, pemetrexed (PEM; 50 mg/kg), brequinar (BRQ; 10 mg/kg), or the combination of PEM and BRQ. Statistical significance was determined by two-way ANOVA. Data are presented as mean ± SEM (n = 8 mice per group). (B) Body weight of mice bearing parental HKP1 lung tumors during treatment with PBS, PEM, BRQ, or PEM + BRQ. (C) Tumor growth kinetics of A549 xenografts treated with PBS, PEM, BRQ, or PEM + BRQ. Treatment was initiated when tumors became palpable (Day 0). BRQ was administered at 10 mg/kg for 5 consecutive days, and PEM was administered at 100 mg/kg on Day 4 of each treatment cycle, 4–5 h after BRQ. Each 5-day treatment period was followed by 2 treatment-free days, and the weekly cycle was repeated. Tumor volume is expressed as fold change relative to Day 0. Statistical significance was determined by two-way ANOVA. Data are presented as mean ± SEM (n = 8 mice per group). Statistical significance was determined by two-way ANOVA; *P < 0.05. (D) Body weight of mice bearing A549 xenografts during treatment with PBS, PEM, BRQ, or PEM + BRQ. Mice were weighed twice weekly.

### Supplementary tables

**S****upplementary table** **1: C****oncordant** **CRISPR** **screen hits**

**S****upplementary table** **2: C****omplete list of** **CRISPR** **screen hits in the** **LLC1** **cell line** **S****upplementary table** **3: C****omplete list of** **CRISPR** **screen hits in the** **HKP1** **cell line**

**S****upplementary table** **4:** **levels of all measured metabolites**

**S****upplementary table** **5: O****ligonucleotides for generation of** **DHODH KO** **and** **PCR** **conditions**

**S****upplementary table** **6: A****ntibody list**

**S****upplementary table** **7. P****rimers**, **CRISPR** **screening parameters and** **PCR** **conditions**

